# POST-MISMATCH STALLING SUPPRESSES ERRORS IN NONENZYMATIC RNA REPLICATION

**DOI:** 10.64898/2026.12.15.774282

**Authors:** Orhan Acikgoz, Collin Nisler, Jahmyl Essex, Jack W. Szostak

## Abstract

Nonenzymatic processes are thought to have been crucial for RNA replication during the origin of life. However, all currently known nonenzymatic copying processes have such high rates of misincorporation that the propagation of a ribozyme only 30-50 nt long would have been impossible due to an inevitable error catastrophe. A proposed mechanism to alleviate this problem is post-mismatch stalling, in which a mismatch on a growing primer slows the subsequent incorporation step. We have quantified the stalling effect of RNA mismatches using 2-aminoimidazolium-bridged dinucleotides as substrates for RNA primer extension. To explain the variation in stalling observed for different mismatches, we carried out thermodynamic studies of mismatch destabilization and MD simulations of mismatched base-pair conformation. Mismatched primer-template complexes experience a 4-to-36-fold decrease in the maximum rate of primer extension with 2AI-bridged cytidine dinucleotides. Surprisingly, the U:G wobble pair results in a 3-fold increase in the maximum rate of primer extension. Overall, because of stalling, genomes that are replicated without errors will be completed faster than copies with errors, allowing errors to be diluted out over cycles of replication. We suggest that this effect would have significantly increased the amount of genetic information that could have been propagated within primordial protocells.

**GRAPHICAL ABSTRACT:** 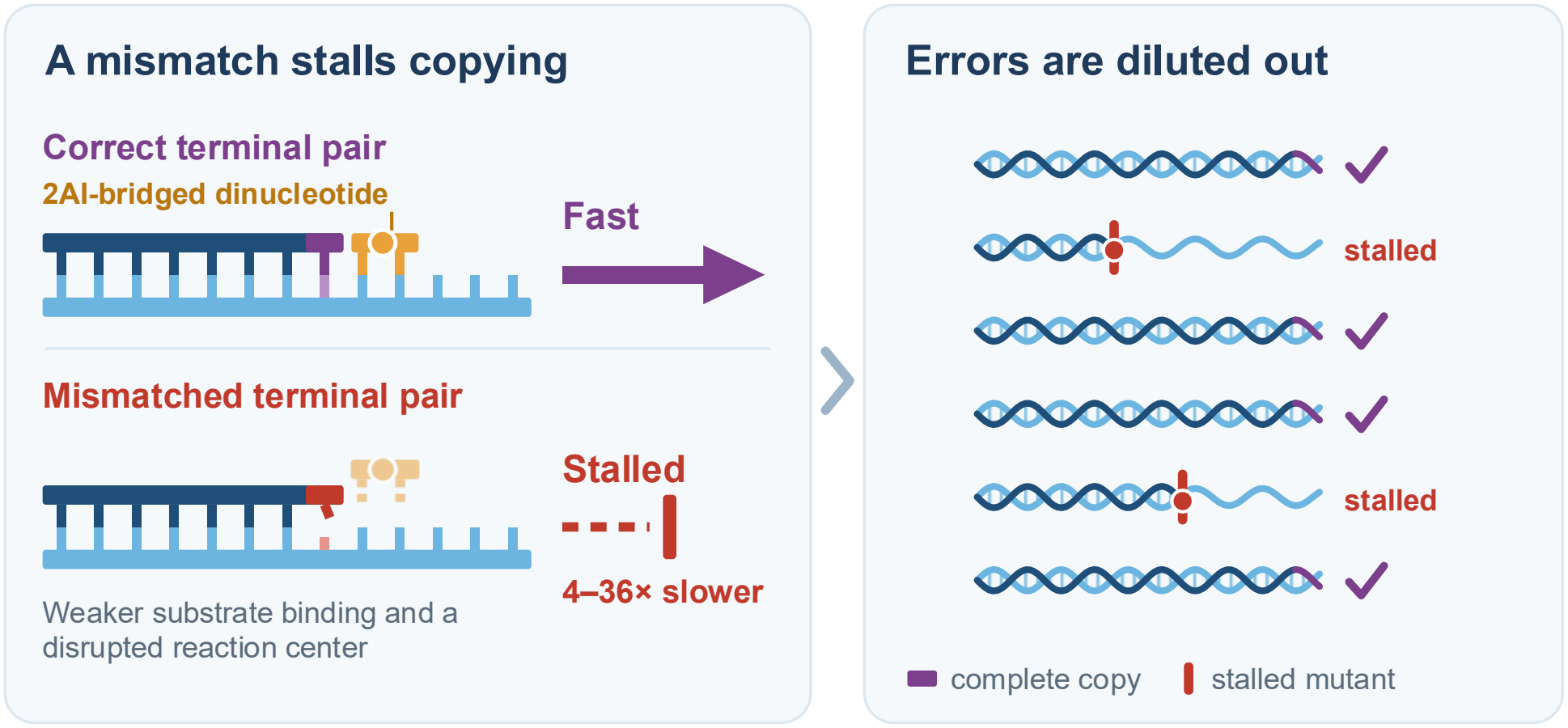

## INTRODUCTION

Modern biology utilizes highly sophisticated enzymes to copy and propagate the information that is encoded in DNA (1), with the fidelity of replication being enhanced through numerous proofreading mechanisms (2, 3). Since complex polymerase enzymes could not have emerged abiotically, replication is likely to have proceeded nonenzymatically at the outset of the RNA world (4, 5). In the absence of evolved molecular machinery, the copying of information in an origin of life context would have been dependent on chemical interactions such as the hydrogen bonding between nucleotides, π-stacking, and the reactivity of the elongating strand and activated nucleotides (6–8). In contrast to enzymatic copying, chemical copying is therefore slow and leads to high misincorporation rates (9, 10).

Poor copying fidelity poses a significant problem to replicating systems. Since there is a chance of introducing a mismatch with each nucleotide addition, the probability of making an exact copy of a given sequence declines exponentially with length. Mathematical models predict that there is a theoretical limit on functional genome length that is imposed by replication fidelity (11). Above this limit, mutations accumulate across generations, and as a result, the wild-type genome is outcompeted by mutants in a scenario known as an “error catastrophe” (12). This relationship between length and fidelity is described by Eigen’s error threshold:

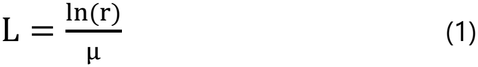

For a given genome length *L* to propagate, the misincorporation rate *μ* needs to be sufficiently low, or the fitness advantage of the wild-type over other mutants *r* must be sufficiently high (Equation 1). If the genome length is above this ratio, the wild-type information cannot be sustained in the population, as demonstrated experimentally with ribozyme RNA polymerases with error frequencies above and below the critical value (13, 14). The error catastrophe has also been demonstrated in RNA viruses, where an external mutagen caused the viral population to go extinct after successive generations due to the high mutational load (15).

The error threshold scenario poses a serious problem for the origin of life, since the lowest error rate yet achieved for nonenzymatic copying is 6% (10, 16). Considering these parameters (μ=0.06, r=e), the maximum genome size that can be replicated is only 17 nucleotides. However, most known ribozymes exceed this length threshold, and longer sequences are generally required to form the secondary structures that support catalytic function. Moreover, a complete cycle of RNA replication requires the copying of both the sense and anti-sense strands, effectively doubling the genome length *L*. Considering known mutation rates and the error threshold, non-enzymatic replication inevitably would have led to the error catastrophe for potentially prebiotic ribozymes that are only 30-50 nucleotides long (17, 18).

Non-enzymatic replication fidelity is limited due to the reliance on weak non-covalent interactions between nucleotides and the lack of specialized error correction mechanisms (19, 20). A proposed solution to the fidelity problem is post-mismatch stalling: after a misincorporation on the elongating primer, the addition of the subsequent nucleotide is significantly slower due to the instability and suboptimal geometry of the mismatched pair (5). This effect results in strands that are extended accurately being completed more rapidly than strands in which mismatches were generated during the copying process. Thus, strands that contain errors will be diluted relative to strands that by chance were completed without errors. This is equivalent to a higher *r* (ratio of reproduction rate of wild-type to mutant) in Equation 1. Previous work has demonstrated the stalling effect using 2′,3′-dideoxy 3′-aminonucleotides and derived a modified equation for the error threshold that incorporates the stalling effect (21). In Equation 2, *S* represents the average stalling factor (i.e. how much faster normal extension is compared to stalled extension). This model demonstrates a clear advantage for post-mismatch stalling as higher *S* results in a suppression of new mutants and an increase in maximum genome length *L*.

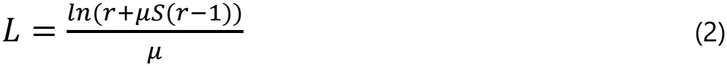

For relatively unreactive substrates, the stalling effect has been difficult to measure as the stalled reactions occur on long time scales, motivating the previous use of 3′-amino nucleotides (21). Subsequent work demonstrated that 2-aminoimidazole activated nucleotides can form 2-aminoimidazolium bridged dinucleotides in an equilibrium reaction (22). These substrates have since served as excellent models for non-enzymatic copying due to their high reactivity and the enhanced template affinity of two nucleotides over one (8, 23, 24). The highly reactive 2-AI bridged dinucleotides thus enabled us to do primer extension reactions on mismatch-terminated RNA primers and measure the degree of stalling in RNA primer-template complexes, which are presumably more relevant to the origin of life (25).

We quantified the post-mismatch stalling effect by measuring the Michaelis-Menten (MM) parameters for primer extension following the four Watson-Crick (WC) primer-template base pairs, and the twelve mismatched primer-template base pairs (Figure 1A). We carried out molecular dynamics (MD) simulations and RNA melting experiments to understand the mechanistic basis for post-mismatch stalling by examining the geometry and stability of the primer-template complex. We show that both *K*_m_ measurements and MD simulations suggest that destabilization of the binding of the incoming bridged dinucleotide is a significant contribution to the stalling effect. Furthermore, stalling increases under unfavorable primer extension conditions such as lower magnesium or substrate concentrations. Surprisingly, while 11 of the 12 mismatches resulted in a decrease in the maximum reaction rate of primer extension, primer extension following a U:G mismatch was faster than after a Watson-Crick base pair. Nevertheless, post-mismatch stalling leads to a significant increase in the maximum possible genome length under a range of potentially primordial conditions and thus may have enabled the evolution of the earliest ribozymes and the emergence of enzymatic copying and error correction.

**Figure 1:**
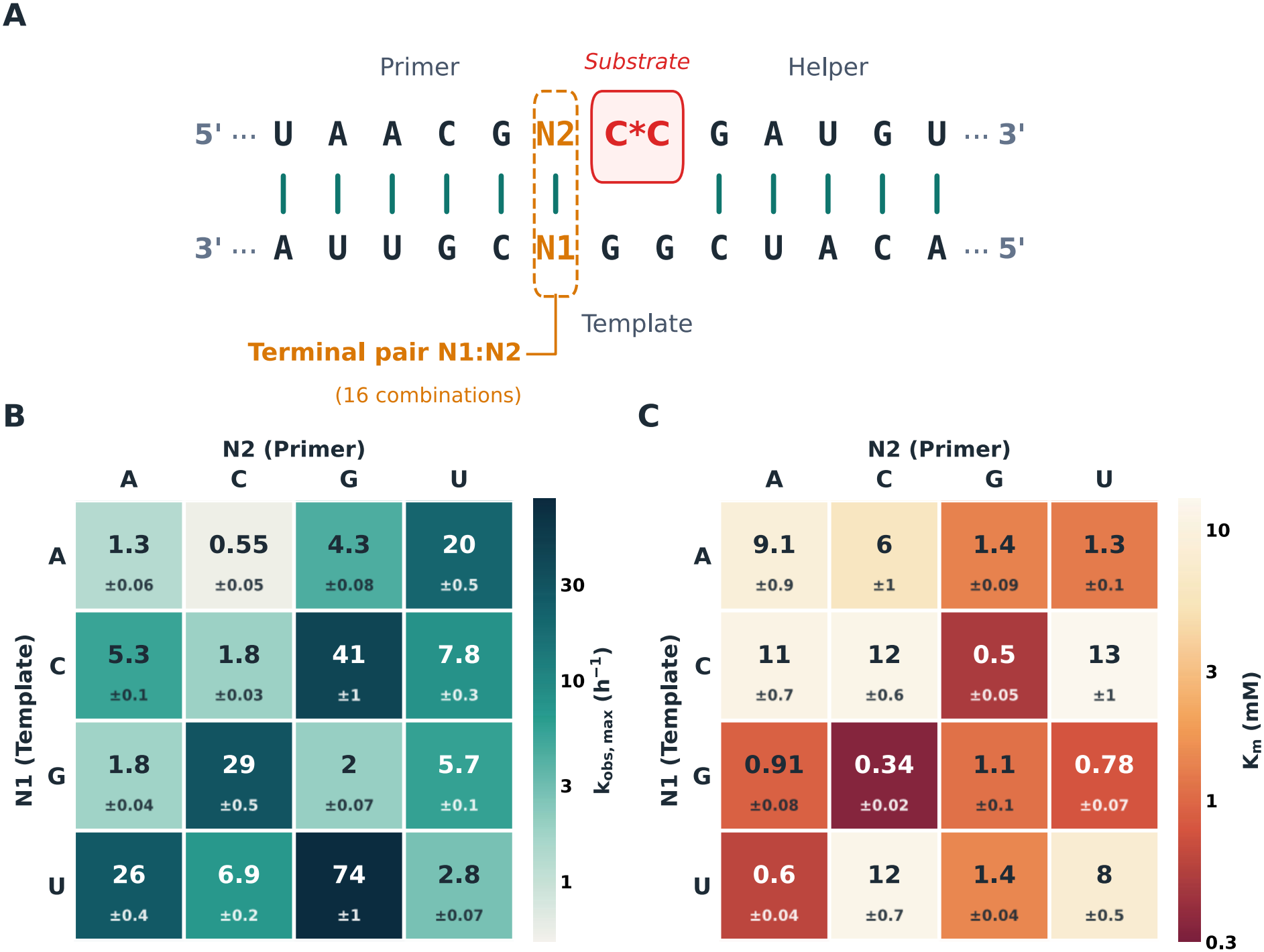
Kinetic analysis of primer extension following Watson-Crick and mismatched base pairs. **(A)** The primer extension construct consists of template, primer and helper strands, and a 2-AI bridged 5’-5’ cytosine dinucleotide (C*C) as substrate. Terminal base pair combinations of N1:N2 were obtained using different combinations of T1-T4 and P1-P4 oligonucleotides (Supplementary Table 1). **(B)** Primer extension reaction rates were measured as a function of C*C concentration. The maximum reaction rates k_obs, max_ (h^-1^) are plotted for each template nucleotide N1, and each terminal primer nucleotide, N2. **(C)** The K_m_ (mM) values reflect the affinity of the C*C substrate for the G-G template. Affinity varies as a function of the identity of the N1 and N2 nucleotides.

## MATERIALS AND METHODS

### General

Reagents for the synthesis of 2AI-activated nucleotides and 2AI-bridged dinucleotides were purchased from Thermo-Fisher unless otherwise noted. Nuclease free water and other stock solutions (NaCl, MgCl_2_, Tris-HCl pH 8, EDTA) were purchased from Invitrogen Thermo-Fisher. The identity of synthesized substrates was confirmed by low-resolution mass spectrometry (LTQ-XL, Thermo-Fisher), and purity was tested through ^31^P NMR spectrometry using a Bruker Avance III 500 MHz NMR. Identity and purity of RNA oligonucleotides were confirmed by LC-MS experiments with an Infinity II LC-MS spectrometer.

### RNA Synthesis and Purification

All RNA oligonucleotides were synthesized with a K&A H-8 synthesizer using 1 μmol controlled pore glass columns (Glen Research). RNA amidites purchased from Chemgenes were dissolved in acetonitrile at a concentration of 67 mM. Synthesis products were cleaved off of the columns using a 1:1 solution of aqueous ammonium hydroxide and methylamine solution (AMA). The column was incubated with 1.5 mL of the solution at room temperature for 15 minutes. The AMA solutions were eluted out of the column and incubated at 65 °C for 15 minutes. The samples were dried and lyophilized overnight to remove residual water. The dry RNA samples were dissolved in 100 μL of DMSO and 125 μL of Triethylamine · 3HF and incubated at 65 °C for 2.5 hours to remove the 2’ hydroxyl protecting group (tert-butyl dimethyl silane). Deprotected RNA dissolved in DMSO and Triethylamine · 3HF was precipitated using 30 μL of 3 M NH_4_OAc and 1 mL of isopropyl alcohol and kept on dry ice for 20 minutes. The precipitate was centrifuged at 15,000 rpm for 10 minutes and the pellet was washed with 80% ethanol and centrifuged twice. The RNA precipitate was dissolved in 95% formamide solution containing 25 mM EDTA and was loaded on a preparative scale 20% denaturing polyacrylamide gel. The gel was run for 2.5 hours at 25 W, the bands containing the desired products were cut out, and the oligos were eluted into an aqueous solution containing 5 mM NaOAc and 2 mM EDTA. The oligonucleotides were desalted using Waters Sep-Pak C18 cartridges. The purified oligonucleotides were dissolved in 100 μL of water and the stock concentration was measured using a NanoDrop UV-Vis absorption spectrophotometer (Thermo-Fisher). The sequences that were used in this study are listed in Supplementary Table S1.

### Nonenzymatic Primer Extension

Mixtures of primer, template and helper oligos were prepared at 7.5, 12.5, and 17.5 μM concentrations respectively, in 1 mM EDTA, 50 mM NaCl, and 50 mM pH 8.0 Tris-Cl. The mixture was annealed by heating to 95 °C for 3 minutes using a thermocycler followed by cooling to room temerature with a ramp rate of 0.1 °C/s. Each 16 μL reaction mixture contained 125 mM MgCl_2_, 250 mM Tris-Cl pH 8.0, and the indicated concentration of 2AI-bridged dinucleotides. 4 μL of the annealed primer/template/helper mixture was added to 16 μL of reaction mixture to start the primer extension reaction. The final reaction contained 1.5, 2.5, and 3.5 μM of primer, template and helper oligos, 100 mM MgCl_2_ and 210 mM Tris-Cl pH 8.0. Time points were collected by adding 1 μL of the reaction mixture to 25 μL of quench buffer that contained 25 mM of EDTA, 1X TBE, and complementary DNA (to sequence T1) in formamide. The extended strands were resolved using a 20% analytical gel and the fluorescently labeled oligos were detected and quantified with an Amersham Typhoon scanner (8).

### Activated Dinucleotide Synthesis and Purification

2-aminoimidazolium bridged dinucleotides were prepared as previously described (26). To 0.3 mmol of 5’-nucleoside monophosphate disodium salt, 0.14 mmol of 2-aminoimidazole hydrochloride was added. The solids were dissolved in 5 mL of anhydrous dimethyl sulfoxide, and 0.4 mL of triethylamine and 1 g of triphenylphosphine were added. The reaction was started by the addition of 0.88 g of dipyridyl disulfide. The reaction mixture was stirred for 30 minutes. The activated nucleotides were precipitated using 2 mL of saturated NaClO_4_ in acetone and 40 mL of acetone. The suspension was centrifuged at 4000 rpm for 10 minutes and the supernatant was discarded. This pellet was washed twice more using a 1:1 mixture of acetone and diethyl ether, and the remaining precipitate was dried under house vacuum. The product was separated from the starting material and byproducts by reverse phase flash chromatography using a 50 g RediSep C18Aq column. A fresh solution of 2 mM TEAB (pH 8) was prepared as the aqueous phase, and the product was eluted over 10 column volumes with a solvent gradient of 0-10% acetonitrile at a flow rate of 40 mL/min. The fractions containing the desired product were confirmed through LR-MS and the samples were lyophilized at -20 °C. Substrates used in this study are listed in Supplementary Table S2.

### Activated Monomer Synthesis and Purification

The synthesis of the imidazole activated monomer was almost identical to the activated dinucleotide synthesis, except that a 5-fold excess of imidazole (1.5 mmol) compared to nucleotide was used. The reaction mixture was then purified using the same work-up protocol used for the activated dinucleotides.

### RNA Melting Experiments

To measure the thermodynamics of all 16 matched and mismatched base pairs at the ends of a duplex, eight different oligonucleotides were synthesized with varying 5′ and 3′ ends. The strands were mixed to obtain total RNA concentrations of 5, 7, 10, 15, 20, 25, and 30 µM in buffer containing 1 M NaCl, 10 mM cacodylate (pH 7.0), and 2.5 mM EDTA. 200 µL of mineral oil was added on top of the samples to avoid evaporation. The absorbance of the seven samples and a reference sample was measured using a Cary 3500 Multicell UV-Vis Spectrophotometer. The samples were cycled between 20 and 80 °C four times (two heating and two cooling cycles) at a ramp rate of 0.2 °C/min (27). The melting temperature (T_m_) was determined for each RNA concentration. The values were fitted to the Van’t Hoff equation to derive thermodynamic parameters, and the uncertainty in the parameters was calculated as previously described (28).

### MD Simulations System Preparation

All systems were prepared using the same protocol in AmberTools24 (tLEaP and ParmEd) (29). The AMBER OL3 RNA force field (ff99bsc0χOL3) was used for standard nucleotides (30). These parameters were applied to the nonstandard nucleic-acid-like residues, including the 2-aminoimidazole (2AI)-bridged dinucleotide and the 3′-O-deprotonated nucleotide. Bonded parameters for the 2AI bridging group were adapted from the ff19SB force field and from the parameter set for phosphorylated amino acids (31). Partial charges for the nonstandard residues were derived by restrained electrostatic potential (RESP) fitting (32) at the HF/6-31G* level of theory using the R.E.D. Server (33). Starting coordinates for each RNA duplex were described in a previous study (34), in which the complex was modeled by alignment to the crystal structure of PDB 6C8E. Mismatches were introduced to the structure using the wDSSR server (web.x3dna-dssr.org). A Mg²⁺ ion coordinated near the primer 3′ terminus in the starting model was kept in each system.

Each complex was solvated in a rectangular box of TIP4P-Ew water (35). 20 Na⁺, 20–21 Cl⁻, and 10–11 Mg²⁺ per system were added to match experimental conditions, resulting in system sizes of 69–75 × 77–80 × 75–81 Å and a total of ∼41,000–51,000 atoms. Monovalent ions used the Joung–Cheatham parameters for TIP4P-Ew (36). Mg²⁺ used the Li–Merz 12-6-4 Lennard-Jones model (37). The ion-induced dipole (C₄) terms were added to the topologies with ParmEd.

To model the activated primer, the 3′-hydroxyl of the primer’s 3′-terminal nucleotide was deprotonated in each system. Starting from the neutral, protonated topology, a ParmEd script removed the HO3′ hydrogen and replaced the partial charges of that nucleotide with RESP charges derived for the 3′-O⁻ species, as described above. One Cl⁻ ion was then removed so the system stayed electrically neutral.

Each system went through the same minimization, heating, and equilibration protocol before production. Minimization and heating were run with sander.MPI, and equilibration and production with the GPU-accelerated pmemd.cuda (Amber24) (38, 39). The particle-mesh Ewald (PME) method (40) under periodic boundary conditions was used to calculate long-range electrostatics with a 9.0 Å cutoff for nonbonded interactions. Bonds involving hydrogen were constrained with SHAKE (41) (tolerance 10⁻⁵ Å), with a 2 fs time step for all dynamics.

The solvent and ions were first minimized for 10,000 steps of steepest descent, with the RNA held in place by positional restraints of 200 kcal mol⁻¹ Å⁻². The whole system was then minimized without restraints at constant volume for 10,000 steps, including 5,000 steps of steepest descent followed by 5,000 steps of conjugate gradient. Next, the system was heated from 100 to 300 K over the first 2 ps of a 40 ps simulation and held at 300 K for the rest, with the RNA restrained at 200 kcal mol⁻¹ Å⁻². Heating used the Berendsen weak-coupling thermostat (τ_T = 1.0 ps) and barostat (1 bar, τ_P = 0.2 ps). The system was then equilibrated without restraints for 50 ps at 300 K and 1 bar under the same coupling scheme.

Production simulations were run in the NPT ensemble at 300 K and 1.01325 bar for 500 ns per system. Temperature was controlled with a Langevin thermostat (collision frequency γ = 1 ps⁻¹) and pressure with a Monte Carlo barostat (τ_P = 1.0 ps). Coordinates were saved every 10 ps.

Trajectories were processed with CPPTRAJ (42). For analysis, frames were sampled at 1 ns intervals. Structural analyses were carried out with a combination of CPPTRAJ, MDTraj, and custom Tcl scripts in VMD (43). Molecular images were rendered in VMD, and plots were made in MATLAB.

## RESULTS

### Rates of Post-mismatch Primer Extension

To quantify post-mismatch stalling in RNA, we conducted primer extension using a construct we have previously used to investigate the kinetics of non-enzymatic primer extension. This construct is comprised of a 26-nucleotide template annealed to a 12-nucleotide primer and a 12-nucleotide helper strand, leaving a two-nucleotide -GG- binding site on the template for the C*C substrate (Figure 1A) (8). Four different templates, and four primers with varying terminal nucleotides, were used in combinations to form constructs with primers terminating in 4 terminal WC pairs and 12 mismatches (Figure 1, Supplementary Figure S1). The rate of primer extension following each template:primer pair was measured as a function of substrate concentration, and the resulting rates were used to derive Michaelis-Menten parameters k_obs, max_ and *K*_m_.

We first characterized the effects of different matched and mismatched base pairs on the rates of the subsequent primer extension step. For the WC-paired constructs (plotted along the diagonal in Figures 1B and 1C), the highest k_obs, max_ was observed for the C:G pair (template:primer, N1:N2) at 41 h^-1^, which is two-fold higher than the least reactive pair, A:U (k_obs, max_ = 20 h^-1^). A similar trend was observed for the binding affinity of the incoming substrate, since extension on G:C, C:G and U:A pairs resulted in *K*_m_ values between 0.3-0.6 mM while the A:U pair led to the weakest substrate binding with a *K*_m_ of 1.3 mM. Thus, the identity of a correctly paired terminal base pair impacts primer extension kinetics, although the effects are relatively small with a range of 2-3 fold. A potential explanation for weaker C*C binding following an A:U base pair is that π-stacking between the primer-terminal uridine and the C*C substrate is weaker compared to the three other bases in WC pairs. This result is consistent with prior work showing that uridine-containing substrates, and especially U*U, exhibit significantly higher *K*_m_ values for primer extension in a similar context (8).

Post-mismatch primer extension exhibited much more widely varying Michaelis-Menten parameters than post-WC primer extension. With one exception, the k_obs, max_ values for post-mismatch primer extension were 4 to 36 times lower than for post-WC primer extension. Among mismatches with high stalling factors, the A:C mismatch stood out as the least reactive with a k_obs, max_ = 0.55 h^-1^, compared to 20 h^-1^ for an A:U template-primer base pair. The four homo-mismatches A:A (1.3 h^-1^), C:C (1.8 h^-1^), G:G (2 h^-1^), U:U (2.8 h^-1^), and the G:A mismatch (1.8 h^-1^) also resulted in low k_obs, max_ values. The mismatch pairs C:A (5.3 h^-1^), A:G (4.3 h^-1^), and G:U (5.7 h^-1^) displayed moderately reduced k_obs, max_ values. The maximal rate of primer extension following a C:A mismatch (5.3 h^-1^) was approximately an order of magnitude greater than following the A:C mismatch (0.55 h^-1^), demonstrating that stalling factors depend on the specific identity of the primer (or template) nucleotide.

These results are broadly consistent with the known thermodynamic stabilities of mismatches at internal positions in an RNA duplex. Primer extension was slowest following the least stable base pairs, such as A:A, C:C, U:U, and A:C (44–46), while primer extension following more stable mismatches such as A:G and G:U exhibited relatively high k_obs max_ values. However, several nucleotide pairs deviate from this trend as primer extension following the relatively stable G:G and G:A pairs was quite slow, while primer extension following the less stable U:C and C:U terminal pairs was relatively fast (47).

Surprisingly, we observed that the maximum rate of primer extension following a U:G mismatch was three-fold faster (74 h^-1^) compared to extension following the correct U:A base pair (26 h^-1^). This could be explained by the high thermodynamic stability of the U:G wobble pair compared to other mismatches, demonstrated also by being the most common mismatch in biological RNA duplexes (48). However, a similar effect is not observed for the inverse G:U mismatch (k_obs, max_ = 5.7 h^-1^), suggesting that thermodynamic stability of the wobble pair alone cannot explain this increase in reactivity, and that the asymmetry of the U:G vs G:U pairs results in considerably different copying rates. Interestingly, this phenomenon was not observed in a previous study on nonenzymatic primer extension, which examined post-mismatch stalling in the very different context of a 3′-amino terminated DNA primer annealed to a DNA template, with imidazole activated nucleotide monomers as substrates (21).

### Effects of Primer-Template Mismatches on Substrate Binding

The weaker binding of a substrate downstream of a mismatch could also contribute to enhanced stalling at sub-saturating substrate concentrations. From the post-mismatch primer extension experiments described above, we extracted *K*_m_ values for the C*C substrate bound to a -GG- template downstream of all matched and mismatched primer-template base pairs.

Assuming that the C*C substrate is in a rapid pre-reaction binding equilibrium, the value of *K*_m_ should approximate the *K*_d_ of the substrate for the template. Primer-template mismatches had a significant and varying impact on the binding of the activated C*C substrate. The four terminal WC pairs led to *K*_m_ values between 0.3-1.3 mM. The C:U and U:C mismatches that led to the highest maximum reaction rate among stalled pairs also displayed the highest *K*_m_ values at 13 and 12 mM, respectively. A similar relationship was observed with the A:C mismatch, where despite having the lowest k_obs, max_, it exhibited a moderately low *K*_m_ (6 mM). Together these observations suggest that strong binding of the substrate does not necessarily enhance reactivity for post-mismatch primer extension. The three homo-mismatches A:A, C:C, and U:U performed similarly with *K*_m_ values of 9.1, 12, and 8 mM respectively. However, mismatches with G on either the primer or template resulted in *K*_m_ values comparable to that of the canonical base pairs. It is possible that mismatch stability accounts partially for this result, since G:U and U:G can form a wobble pair, and the remaining three purine-purine mismatches are relatively stable compared with other mismatches. Collectively, mismatches destabilize the binding of the substrate, but this effect is much stronger for Y:Y, C:A, A:C and A:A mismatches as they led to *K*_m_ values up to 26-fold higher than the WC pair, whereas all G mismatches only slightly destabilize substrate binding. In a prebiotic scenario, an increase in *K*_m_ without changing the available substrate concentration is expected to decrease copying rates. Therefore, the decrease in substrate binding affinity downstream of mismatches is a significant component of the observed stalling effect.

Primer extension following the G:A mismatch exhibited unexpected elongation by up to three nucleotides, most likely due to the formation of an extrahelical bulge after the first elongation step (Supplementary Figure S2). Since there is only a two-nucleotide gap between the primer and helper, the primer should extend by no more than two nucleotides. However, the A-terminated primer in a G:A mismatch was rapidly extended by up to three nucleotides. The +3 and strong +2 band suggests that the +1 C can base pair with the upstream G on the template, creating a bulge consisting of a single A. If this occurred, the terminal primer-template base pair would become a canonical G:C base pair, allowing continued primer extension to occur without stalling. This experiment illustrates how mismatches can induce aberrant structures during nonenzymatic template copying.

### Calculation of Stalling Factors

The stalling factor of a mismatch is defined as the rate of primer extension following a WC base pair divided by the rate of primer extension following the mismatch. This is a unitless metric describing the advantage that accurately extended primers have over primers ending with 3′-mismatches, with respect to the next step of primer extension. Stalling factors are a function of both the identity of the base pair, and the concentration of the substrate for primer extension. For example, at saturating substrate concentrations a primer ending in a G:G mismatch extends with k_obs, max_ = 1.96 h^-1^ while a primer ending with a correct G:C base pair extends with k_obs, max_ = 29.2 h^-1^. Using these values, the stalling factor for the G:G mismatch, at saturating substrate concentration, can be calculated as follows:

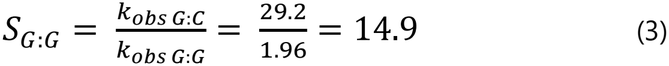

Since all mismatches destabilize the binding of the downstream C*C substrate, stalling factors decrease as substrate concentrations become saturating, and the lowest possible stalling is observed when primer extension rates approach k_obs, max_. We calculated the stalling factors for primer extension rates at saturating substrate (C*C) concentrations (Figure 2A). By default, the terminal Watson-Crick base pairs are not stalled (S=1). The highest stalling factors were observed for A:C, and C:C mismatches and, except for the U:G mismatch, the remaining base pair combinations exhibited stalling factors between 4-17. Due to the higher reactivity of the U:G mismatch compared to U:A, it exhibited a stalling factor below 1 (*S_U:G_* = 0.35), i.e. primer extension following a U:G mismatch is more efficient than following a Watson-Crick base pair.

**Figure 2:**
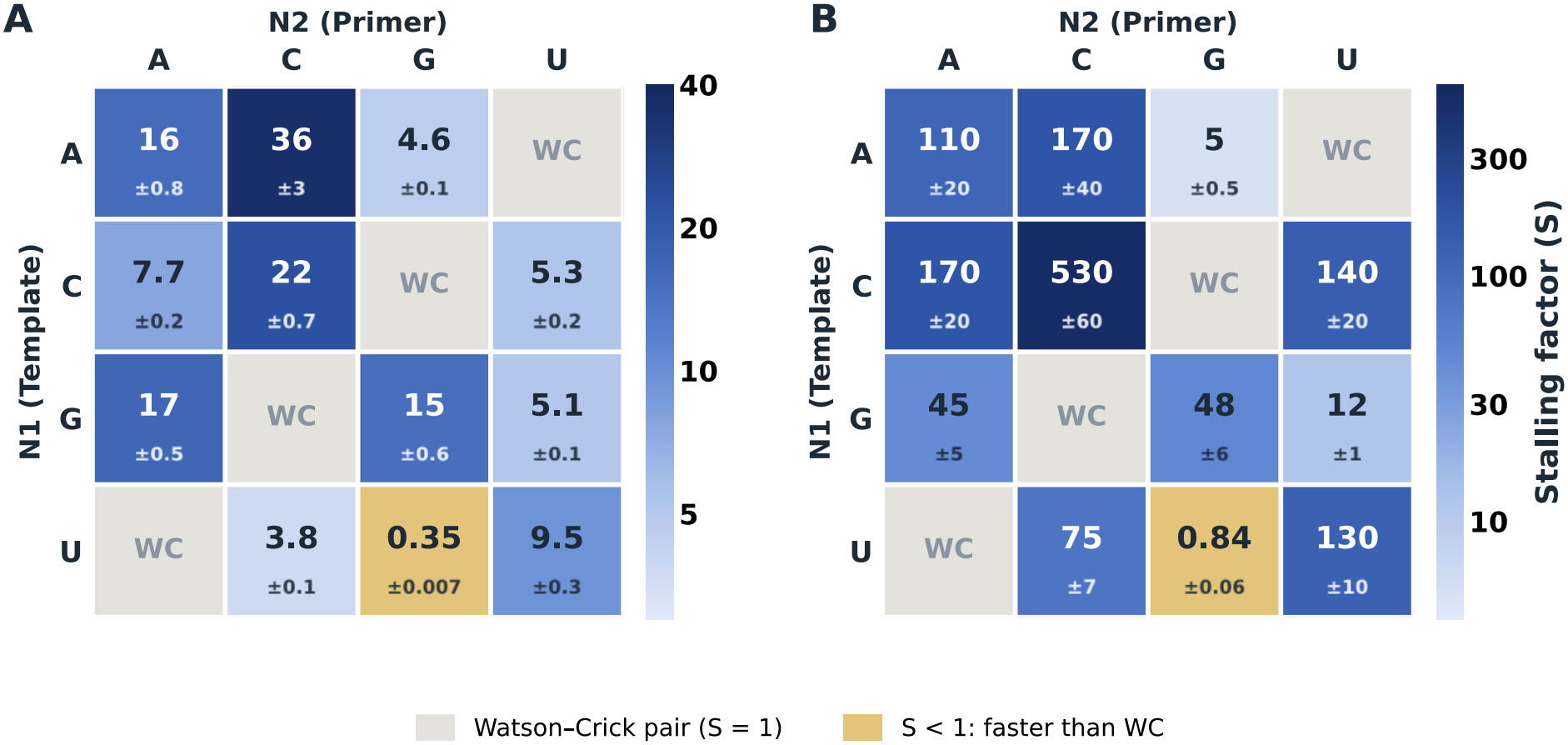
Calculated stalling factors for each terminal mismatch. **(A)** Stalling factors for terminal mismatches at saturating C*C substrate concentration (values calculated as the ratio of k_obs, max_ values in Figure 1B). **(B)** Stalling factors of mismatches at sub-saturating substrate concentration, extrapolated to 0 mM substrate (calculated using Equation 5). Uncertainty in stalling factors is calculated from the error propagation of the MM parameters of primer extensions.

The nature and concentrations of primer extension substrates in any particular prebiotic setting are unknown, and nucleotide specific concentrations may vary widely. To understand the implications of different concentration regimes, we calculated stalling factors as a function of substrate concentrations. To calculate the stalling factor at any substrate concentration, the Michaelis-Menten equation (Equation 4) can be substituted into the numerator and denominator of the stalling equation (Equation 3) to derive a third equation that describes the stalling effect as a function of substrate concentration (Equation 5). The Michaelis-Menten k_obs, max_ and *K*_m_ parameters for the Watson-Crick paired and mismatched termini are denoted with the subscript WC or M, and the substrate concentration is denoted as [S].

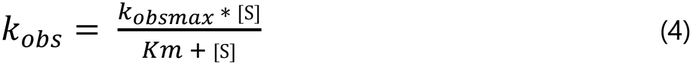

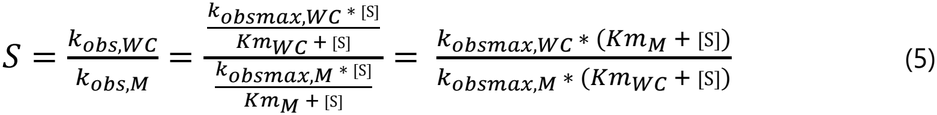

At very high substrate concentrations, the stalling factor can be approximated as the ratio of k_obs, max_ of the correct vs mismatched base pair. At lower concentrations, as [S] approaches zero, the stalling factor also depends on the change in *K*_m_ due to a mismatch. For mismatches that cause a substantial increase in *K*_m_, as observed for C:C vs C:G (12 vs 0.5 mM), the stalling factor is much higher at low concentrations. Conversely for mismatches with relatively low *K*_m_ values, such as G:A vs G:C (0.91 vs 0.34 mM), stalling factors are relatively unchanged at lower substrate concentrations and remain close to the ratio of maximum reaction rates.

The stalling factors as a function of C*C substrate concentration are plotted in Figure 3 for all twelve mismatches. For mismatches that significantly decrease the substrate binding affinity, low substrate concentrations result in a greatly increased stalling factor. Mismatches such as C:C, C:A, A:C, A:A, U:C, C:U, and U:U can have stalling factors that are an order of magnitude higher at low substrate concentrations compared to saturating concentrations. The remaining mismatches, especially those that contain a G on the primer or template, such as G:U, G:A, G:G and A:G, display only a modest increase in stalling with decreasing substrate concentrations. The stalling factors in Figure 3, extrapolated to zero substrate concentration (representing the highest possible stalling), are plotted in Figure 2B. Thus, while high substrate concentrations are favorable for nonenzymatic copying efficiency, they also lead to a lower degree of stalling, which implies a smaller effect on copying fidelity.

**Figure 3:**
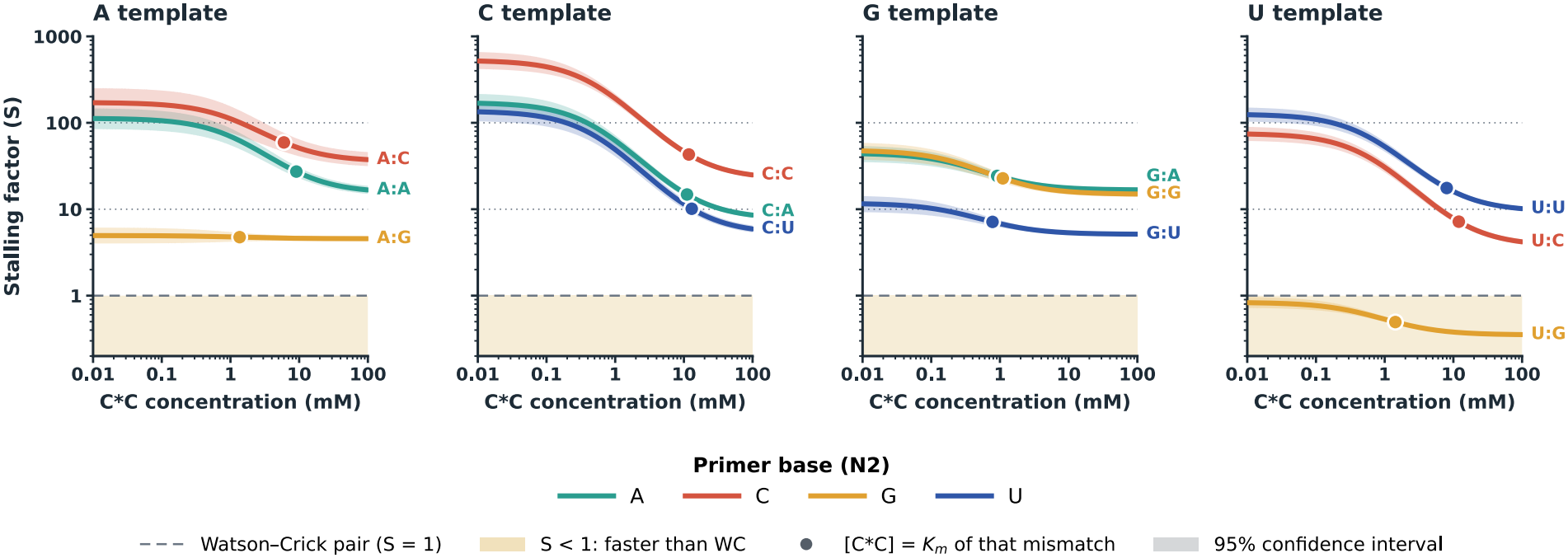
Stalling factors of mismatches as a function of substrate concentration (S=k_obs,WC_/k_obs,M_). S=1 denotes the rate of primer extension of the WC paired primers. Mismatches are denoted as template-primer (T:P) combinations. The plots are derived from Equation 5 and the Michaelis-Menten parameters of the mismatches and WC pairs (Figure 1B and 1C). The shaded areas denote 95% confidence intervals that are derived from Monte Carlo simulations using the uncertainty in the MM parameters.

### U:G Mismatches Enhance Primer-Extension Rate in Diverse Systems

In order to explain the observation that the rate of primer extension following a U:G mismatch was higher than following a Watson-Crick base pair, we asked whether this result was generalizable to U:G mismatches in different contexts, or was specific to the RNA sequence, construct, and substrate used above. To accomplish this, we repeated the primer extension reaction rate measurements following a terminal U:G pair (Figure 1) in the absence of a downstream helper strand (Supplementary Figure S3), with imidazole activated monomers (Supplementary Figure S4), and with the three other homo-bridged-dinucleotides as substrates: A*A, U*U, G*G (Supplementary Figure S5). In parallel, we also measured primer extension rates using the terminal U:A pair as a reference for the rate enhancement due to the wobble pair (Supplementary Table S3).

As expected, removal of the helper oligonucleotide resulted in a significant decrease in the affinity of the C*C substrate for the primer-template complex. The *K*_m_ of the substrate for binding adjacent to a U:A pair increased by ∼90-fold in the absence of the helper oligonucleotide, and the *K*_m_ for binding next to a U:G wobble pair increased by ∼60 fold. These effects are consistent with the loss of 2-3 kcal/mol of binding energy due to stacking of the substrate C next to the A of the helper strand. The k_obs, max_ for primer extension following U:A decreased by ∼3-fold in the absence of the helper strand. This result is consistent with prior results showing that weakly binding substrates tend to exhibit lower reaction rates, possibly because the substrate is less well ordered in the reactive complex. Interestingly, k_obs, max_ for primer extension following U:G also decreased in the absence of the downstream helper oligonucleotide, but to a lesser extent of 1.7-fold compared to 3-fold (Supplementary Table S3, Figure S3). As a result, in the absence of a helper, the k_obs, max_ for primer extension following a U:G was 5-fold faster than when following a U:A. Thus, the enhanced rate of primer extension after a U:G mismatch is independent of the presence of a downstream helper oligonucleotide.

We next asked if the faster rate of primer extension following a U:G wobble pair would also be observed with a mononucleotide substrate. To restrict template binding to a mononucleotide, we designed a 13-nucleotide helper oligonucleotide that leaves a single nucleotide gap on the template between the primer and the helper. Since 2-aminoimidazole activated nucleotides are known to form 2AI-bridged dinucleotides *in situ*, we used 5’-CMP activated with imidazole. As expected, the affinity of the mononucleotide substrate is much lower than that of the C*C bridged dinucleotide, but mononucleotide binding was the same within error next to a terminal U:A or U:G. However, the rate of primer extension following the U:G mismatch was still 2-fold higher than following a U:A base pair (Supplementary Table S3, Figure S4).

Finally, we asked whether alternative bridged-dinucleotide substrates would also exhibit faster primer extension following a terminal U:G vs. U:A. We prepared G*G, A*A and U*U for these experiments, and used each with complementary templates, i.e. -CC-, -UU- and -AA- in the 2-nt substrate binding gap, respectively. In all three instances, primer extension following the U:G mismatch had a higher k_obs max_ compared to the control experiment with a terminal U:A pair, but the degree of rate enhancement varied among the activated dinucleotides. The G*G substrate led to a 6-fold increase in maximum reaction rate while also having a 7-fold higher *K*_m_ value for primer extension following the U:G mismatch compared to U:A. For A*A, the kinetic results were similar to those seen with the C*C substrate. Meanwhile, the rate enhancement of the U:G mismatch over U:A was minimal (1.2-fold) when U*U substrates were utilized (Figure S5, Supplementary Table S3).

Our group has previously demonstrated that replacing uridine with 2-thiouridine leads to enhanced nonenzymatic copying of A-rich templates, because of the stronger s^2^U:A base pair. In addition, s^2^U substitution can improve the fidelity of non-enzymatic RNA copying because of the destabilized s^2^U:G base pair (49, 50). We asked whether a 3′-terminal s^2^U:G mismatch would enhance post-mismatch primer extension or stall extension due to the lower stability of the s^2^U:G base pair compared with the canonical U:G wobble pair. Compared to s^2^U:A, s^2^U:G resulted in a 4-fold reduction in the maximum rate of post-mismatch primer extension (Supplementary Figure S6). Thus, a non-canonical alphabet containing s^2^U may reduce the propagation of A → G mutations through stalling, in contrast with the enhanced post-mismatch synthesis observed with the canonical U:G wobble pair.

### The Impact of Environmental Conditions on the Stalling Effect

Given the wide range of possible conditions on the early earth, we asked how variations in reaction conditions such as Mg^2+^ concentration, temperature, and the presence or absence of helper oligonucleotides would impact the rates of primer extension following mismatched and WC paired primers. To test these parameters, the U:C base pair, which leads to strong stalling, was selected as a model mismatch and compared to the U:A pair as a control (Figures S3 and S7, Supplementary Tables S4 and S5).

Mg^2+^ is a catalyst of nonenzymatic primer extension but also stabilizes RNA duplexes and mismatches (51, 52). We hypothesized that a lower Mg^2+^ concentration would lower the reaction rates while disproportionately affecting mismatches. We therefore generated Michaelis-Menten plots at 5, 25, 100 and 200 mM Mg^2+^ for primer extension following U:C and U:A terminal pairs. As expected, the reaction rates for primer extension following both U:A and U:C decreased with decreasing Mg^2+^ concentration. However, the change did not affect the reaction kinetics to the same extent, as the stalling effect became weaker at higher Mg^2+^ concentrations (Supplementary Table S4, Figure S7). Thus, there is a tradeoff between increased reaction rate with increasing Mg^2+^ concentration, and decreased stalling and therefore lower effective fidelity.

As expected, the removal of the helper strand decreased both the maximum reaction rate and binding affinity for the primer extension reactions on a terminal U:C and U:A pair. However, the extension rates of the two constructs were not affected to the same extent. With the helper, the k_obs,max_ with the U:A pair is 3.8 times faster than U:C (26 h^-1^ vs 6.9 h^-1^). Without the helper strand, the maximum rate for the U:A and U:C pairs dropped to 9.3 and 0.64 h^-1^, respectively. Thus, the stalling factor at saturating conditions increased from 3.8 to 14.5 as stalled primers suffer a larger kinetic penalty from the removal of the helper oligo (Supplementary Table S5, Figure S3).

Finally, we tested the dependence of stalling on temperature. Higher temperatures typically accelerate primer extension but also destabilize substrate binding to the primer-template complex and can also destabilize the primer/template interaction. We therefore compared primer extension reactions conducted at 4, 20, 30, 40, and 50 °C, using 5 mM of C*C as the substrate. Overall, temperature had the opposite effect on mismatched and WC paired termini. WC paired termini displayed higher reaction rates at high temperatures, as observed for U:A until 40 °C, but a drop in extension rate was observed at 50 °C as the primer and substrate were destabilized. The destabilization of the primer-template pairing at 50 °C is consistent with nearest neighbor models that predict a T_m_ of 60-63 °C for the 12-nt primers. In contrast, the rate of post-mismatch primer extension continuously decreased at higher temperatures. Thus, the stalling factor progressively increased with higher temperatures (Figure 4). Therefore, high temperatures stand out as a prebiotic condition that favors both non-enzymatic copying efficiency and the stalling effect.

**Figure 4:**
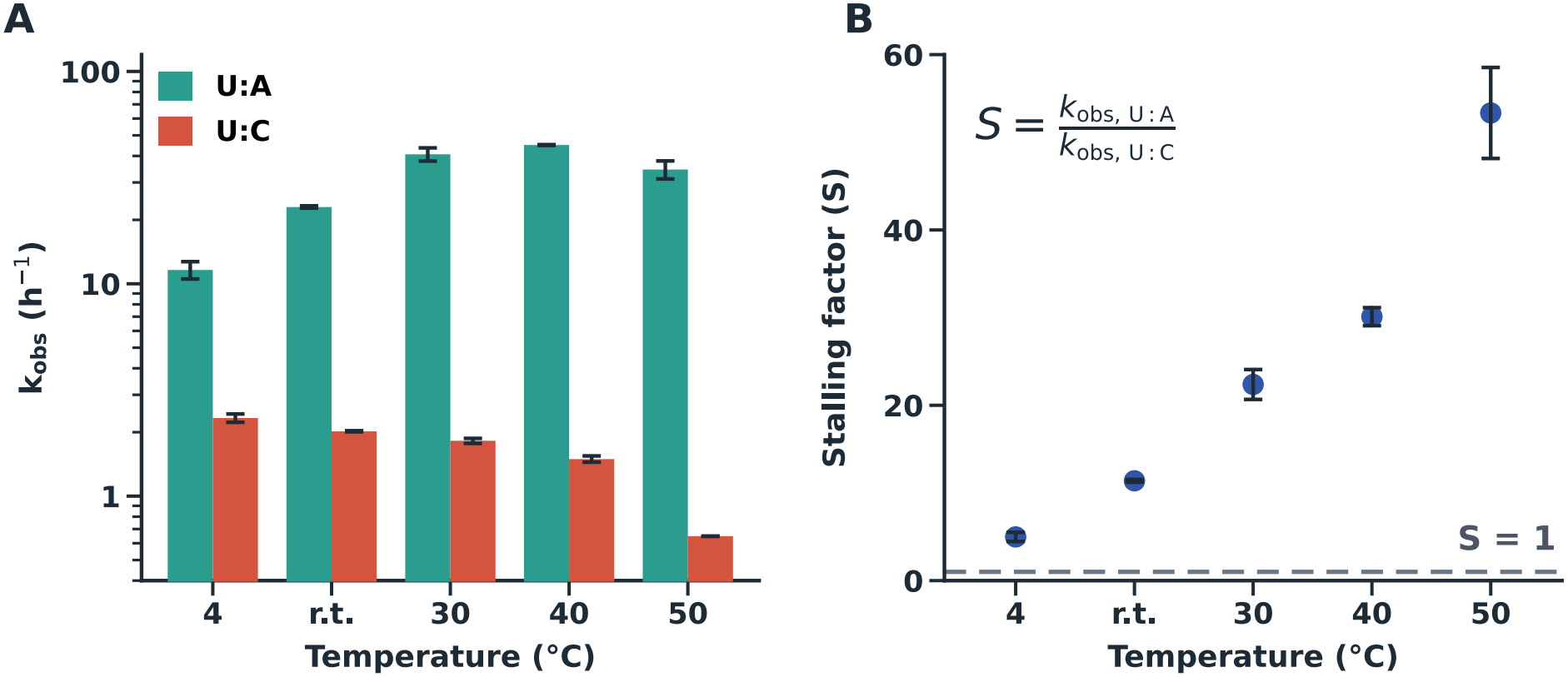
Dependence of stalling on temperature. Reaction rates are plotted for primer extension following the U:C (T:P) mismatch vs. the U:A pair, at 5 mM C*C substrate concentration. Construct and the remaining reaction conditions are identical to those used for the kinetic experiments at room temperature (Figure 1). Stalling factors are calculated as the ratio of primer extension rates (k_obs, U:A_/k_obs, U:C_).

### Thermodynamics of RNA Duplexes with 3′-terminal Mismatches

We hypothesized that base pair stability could potentially explain the kinetic parameters and stalling factors that were obtained for the mismatch combinations since unstable RNA termini have a higher chance of fraying, which would displace the 3′-hydroxyl and disrupt the π-stacking interactions between the primer and substrate. We examined duplex stability using all combinations of 5′ and 3′ terminal nucleotides in RNA melting experiments (Table 1, Supplementary Figure S8). However, little to no correlation was found between mismatch stability, and stalling factors at saturating substrate concentrations (Supplementary Figure S9).

**Table 1:**
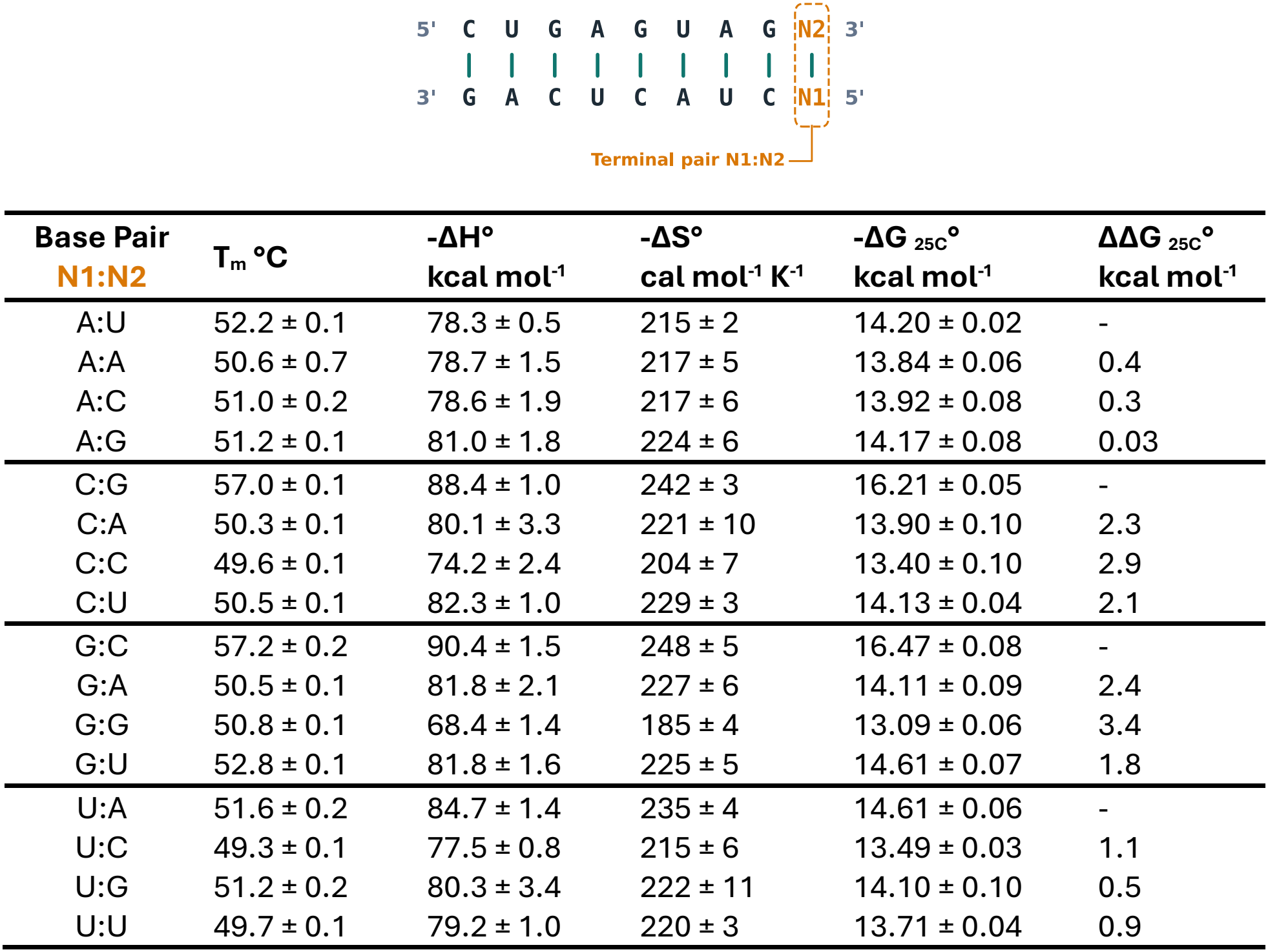
Thermodynamic parameters for duplex formation. Melting experiments were carried out in 1 M NaCl, 10 mM sodium cacodylate, and 2.5 mM EDTA. Four heating and cooling cycles were performed between 20 and 80 °C. Two 9-nucleotide strands with varying terminal base pairs were used. The mismatches are denoted as N1:N2 (template:primer). The ΔΔG values represent the thermodynamic penalty for replacing the terminal Watson-Crick pair with the given mismatch.

In contrast to reactivity, the binding affinity of the substrates was correlated with the stability of terminal mismatch pairs, when compared in subsets with the same 5′ template bases (Figure 5). This correlation is particularly striking when considering G as the template nucleotide. The G:G mismatch is the least stable of the four pairs with a template G and confers the highest *K*_m_ for the C*C substrate. Considering A as the template nucleotide, the A:G mismatch is comparable to the canonical A:U pair in terms of stability (-ΔG = 14.17 vs 14.20 kcal/mol, Table 1) while also conferring a similar *K*_m_ value in primer extension reactions (1.4 vs 1.3 mM).

**Figure 5:**
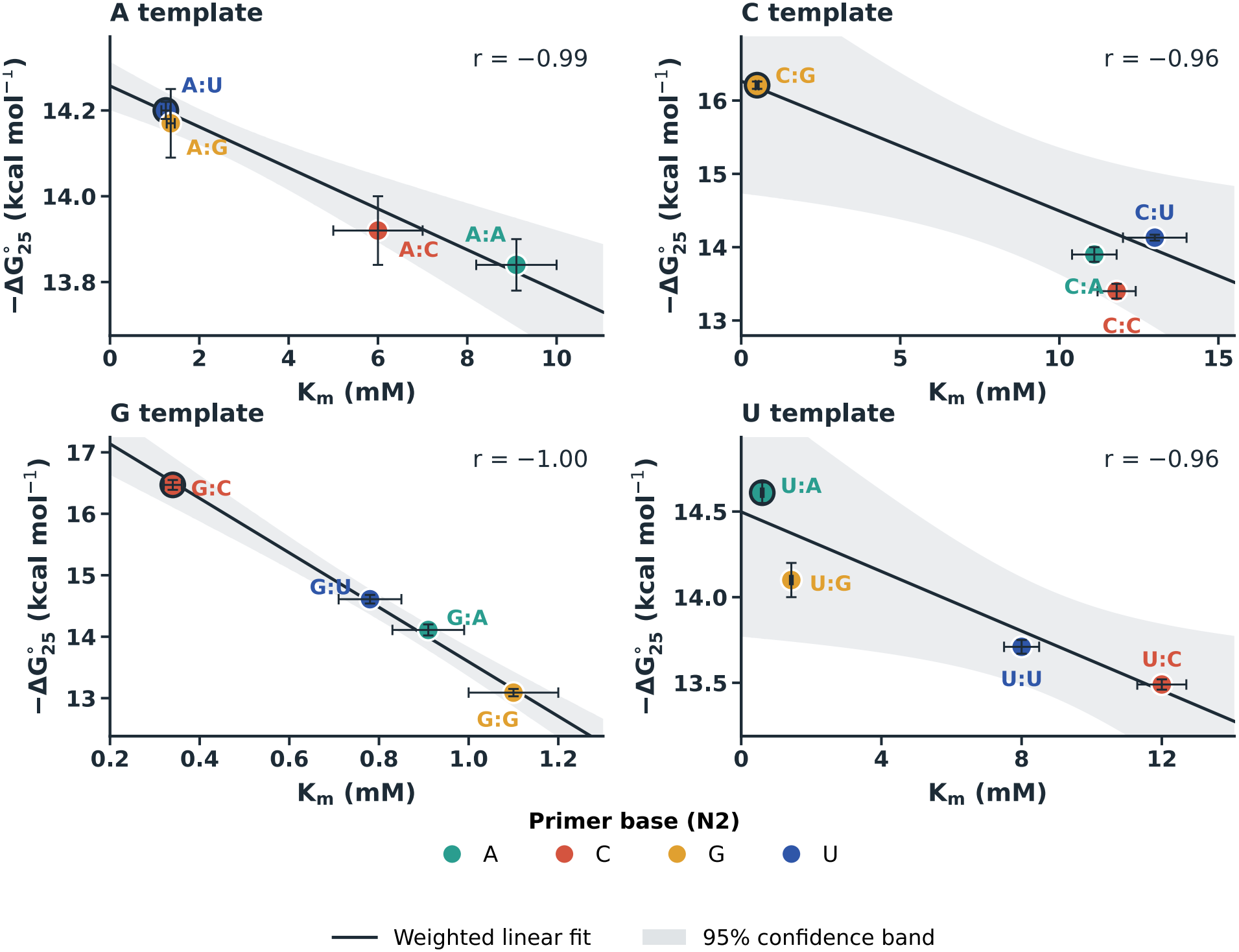
Terminal mismatch stability (Table 1) versus the *K*_m_ of the C*C substrate for primer extension following the mismatch (Figure 1C). The mismatches are grouped based on the identity of the 5’ ends and are labeled as 5′-Nucleotide:3′-Nucleotide. Error bars denote the standard errors in *K*_m_ and -ΔG_25_. Shaded bands are 95% confidence bands of the fitted line (t-distribution, 2 degrees of freedom). r is the weighted Pearson correlation coefficient for each group.

### MD Simulations of Stalled Primer Extension Reactions

To understand the effect of mismatches on the structure and dynamics of the primer extension system, including reaction rates and substrate binding, we carried out molecular dynamics simulations on a subset of mismatches. A truncated version of the primer/template/substrate complex corresponding to the experimental setup (Figure 1A) was built for C:G, U:G, U:C, A:G, G:A, and A:C template/primer pairs and simulated for 500 ns (Figure 6 A; see SI for details). To determine the impact of the terminal primer base pair on the structure of the reaction center and the overall duplex, several parameters were measured throughout the simulation. These include base-stacking and base-pairing stability, distance between the primer 3′-O and the P of the adjacent phosphate of the bridged dinucleotide, angle of attack between the primer 3′-O and the scissile P–N bond, and sugar puckering angle of the 3′-terminal primer nucleotide (Fig. 6 B-C).

**Figure 6:**
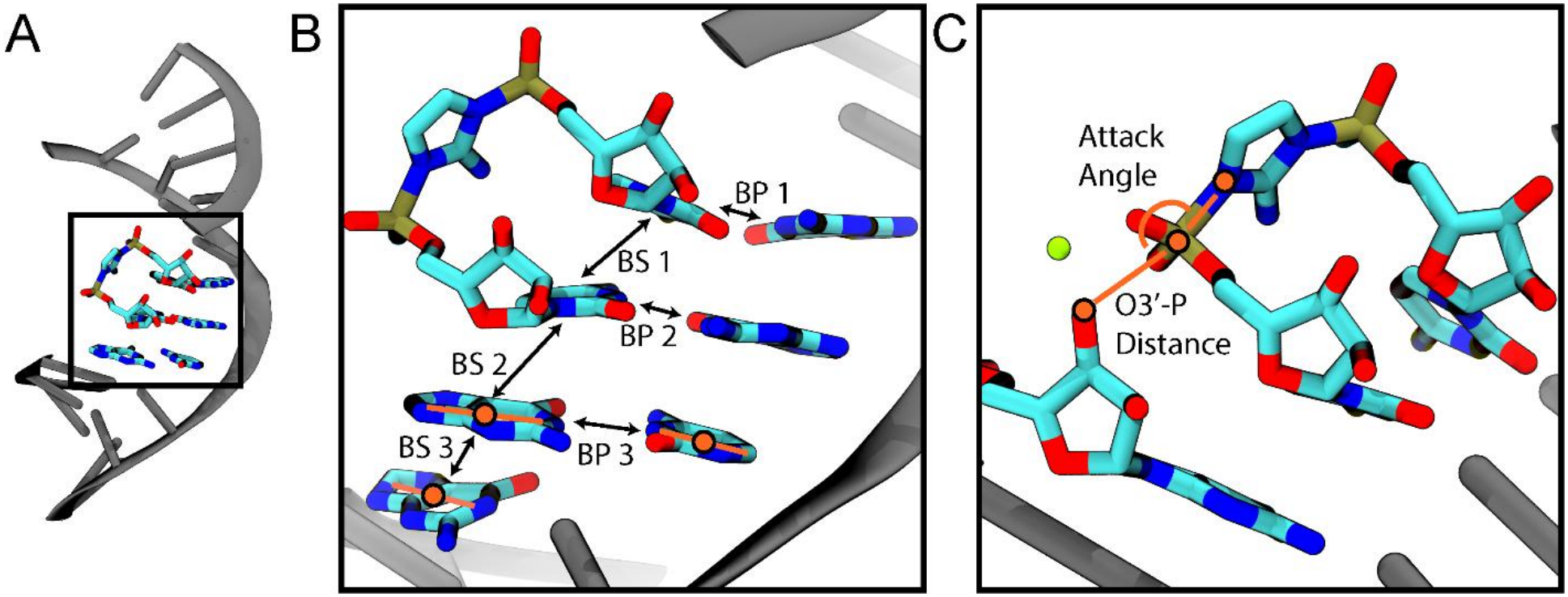
Overview of the simulation systems and measured parameters. **(A)** The duplex is shown in grey cartoon representation. The reaction center, defined as the terminal 3ʹ nucleotide, the 2AI-bridged dinucleotide, and the corresponding template nucleotides, shown in licorice representation. Hydrogens removed for clarity. **(B)** A zoomed in view of (A), with the measured base pairs (BP) and base stacks (BS) labeled. Center of mass and planes, from which the measurements are calculated, are indicated for representative nucleobases in orange circles and lines. **(C)** A zoomed in view of (A), where the attacking O3ʹ, reactive P, and N of 2AI moiety are labeled with an orange circle. The O3ʹ-P distance and attack angle parameters are labeled. The catalytic Mg^2+^ ion is shown in yellow.

The stability of the base-stacking and base-pairing interactions broadly correlates with reaction rates, although there are some exceptions (Supplementary Figures S10-S13). To varying degrees, mismatches created steric strain in the duplex that was relieved upon adopting alternative, non-canonical base-pair interactions (Supplementary Figures S12 H-I), or through complete unbinding of template/primer or template/bridged dinucleotide base pairs (Supplementary Figures S12 H-I, S13 H-I, and S14). This effect is apparent when comparing A:C, the slowest reacting system that was simulated, to the canonical C:G system. All three base-stacking interactions (Figure 6B) measured for C:G retained a nucleobase orientation angle below 45° and a center of mass distance below 6 Å, indicating a stable, low energy interaction during the simulation (Figure 7A). While base pair 1 was slightly more stable in A:C, base pairs 2 and 3 were far less stable compared to C:G (Figure 7B). This instability is the result of the formation of a wobble A:C pair involving the exocyclic oxygen that reduces steric strain but disrupts base stacking (Figure 7D).

**Figure 7:**
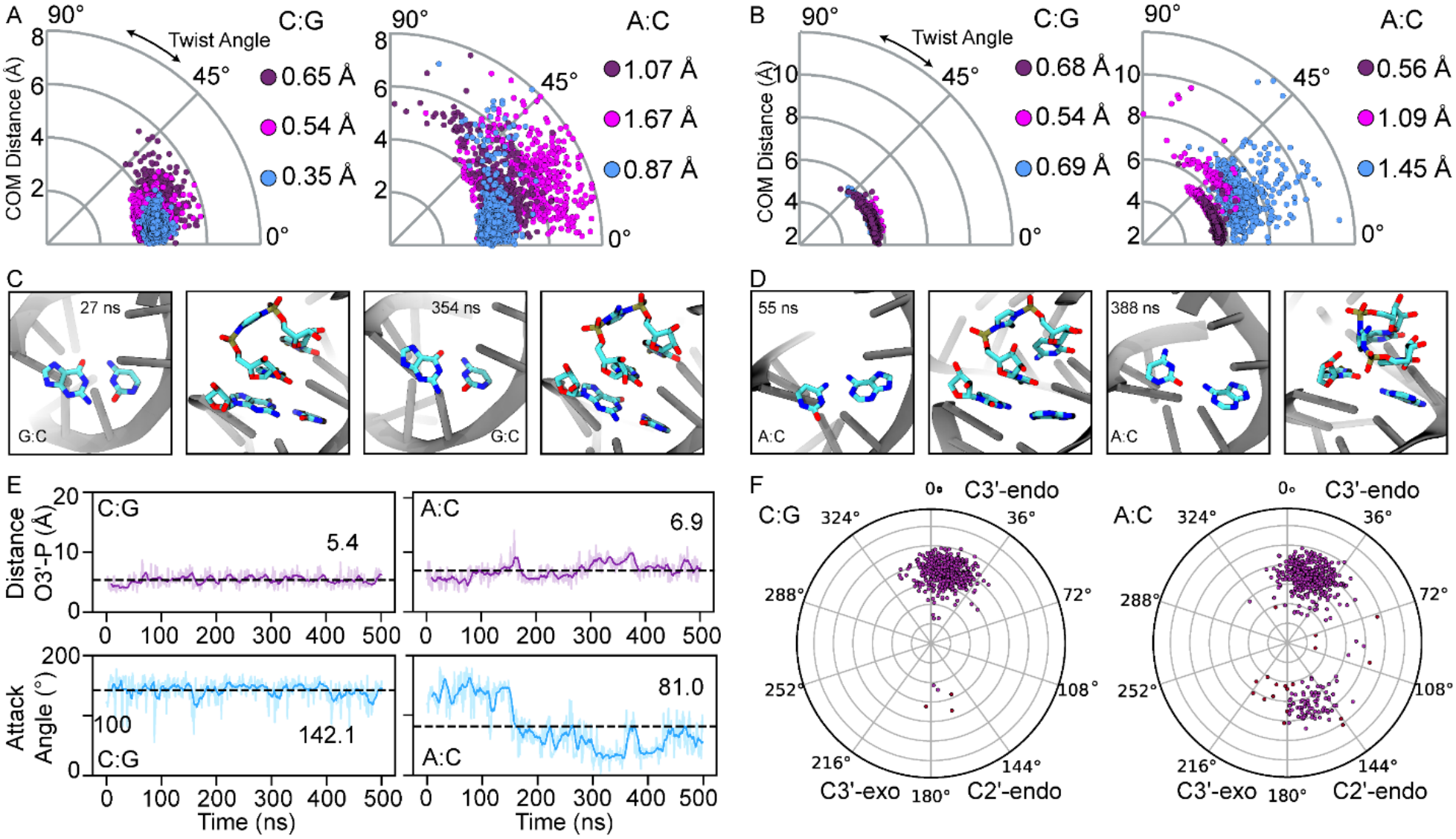
The A:C mismatch induces dynamic instability in the reaction center. **(A)** The angle between the planes of the stacked nucleobases is plotted against the center of mass distance between the stacked bases for BS 1 (dark purple), BS 2 (pink), and BS 3 (blue) for the indicated systems. Each data point is a frame of the simulation, and the number indicates the average distance of the cluster from the centroid. **(B)** The angle between the planes of the paired nucleobases is plotted against the center of mass distance between the paired bases for BP 1 (dark purple), BP 2 (pink), and BP 3 (blue) for the indicated systems. Each data point is a frame of the simulation, and the number indicates the average distance of the cluster from the centroid. **(C)** The G:C base pair is shown from the top (left panels; 2AI excluded for clarity) and from the side (right panels) at the indicated time point. The G:C stays stably bound throughout the simulation. **(D)** The A:C base pair is shown from the top (left panels; 2AI excluded for clarity) and from the side (right panels) at the indicated time point. The A:C adopts an alternate base pair that disrupts base stacking. **(E)** O3ʹ-P distance (top) and attack angle (bottom) are shown for the indicated systems. C:G exhibits shorter O3ʹ-P distance and higher attack angle. **(F)** The puckering angle of the 3ʹ-terminal primer sugar is shown for the indicated systems. C:G inhabits the C3ʹ-endo conformation more often than does A:C.

Consistent with the observed relationship between base-stacking and base-pairing stability and reaction rate, systems with faster experimental reaction rates tended to adopt configurations more favorable for nucleophilic attack, including lower O3′–P distances, attack angles closer to 180°, and C3ʹ-endo sugar-puckering angles (Supplementary Figures S15 and S16). This suggests that greater dynamic stability of the reaction center favors conformational sampling of preorganized states conducive to in-line attack. Mismatches disrupt the base-pairing and base-stacking networks that maintain this stability, reducing the propensity of the reaction center to adopt productive conformations. Comparison of A:C with the canonical G:C pair illustrates this effect, where the alternative base-pairing geometry adopted by A:C disrupts reaction-center preorganization (Figure 7E–F), providing a molecular explanation for its reduced experimental reaction rate. Together, these results suggest that the stalling effect arises from steric disruption of individual interactions that reduces the ability of the reaction center to consistently sample catalytically competent geometries.

### Why is Post-U:G Primer Extension Faster?

While U:G consistently adopted favorable configurations across the measured parameters (Supplementary Figures S10–S13 and S15–S16), C:G exhibited similarly favorable values despite a two-fold slower reaction rate (Figure 1B). We therefore investigated whether differences in duplex dynamics could explain the enhanced U:G reaction rate. In the following simulations, the primer 3′–hydroxyl was deprotonated. The U:G base pair exhibited lower backbone and reaction-center RMSDs than the C:G base pair (Figure S14 and Figure 8A), suggesting greater structural stability. To characterize these dynamics, backbone phosphate positions were projected onto the *x–y* plane throughout the simulations. The U:G system exhibited less phosphate positional spread than the C:G system, resulting in a more compact duplex (Figure 8B–D). The largest differences occurred near the 3′ end of the template, where the backbone clamps against the primer backbone through Mg²⁺-mediated interactions (Figure 8D). The U:G system more frequently adopted this closed conformation, providing a structural basis for its greater stability.

**Figure 8:**
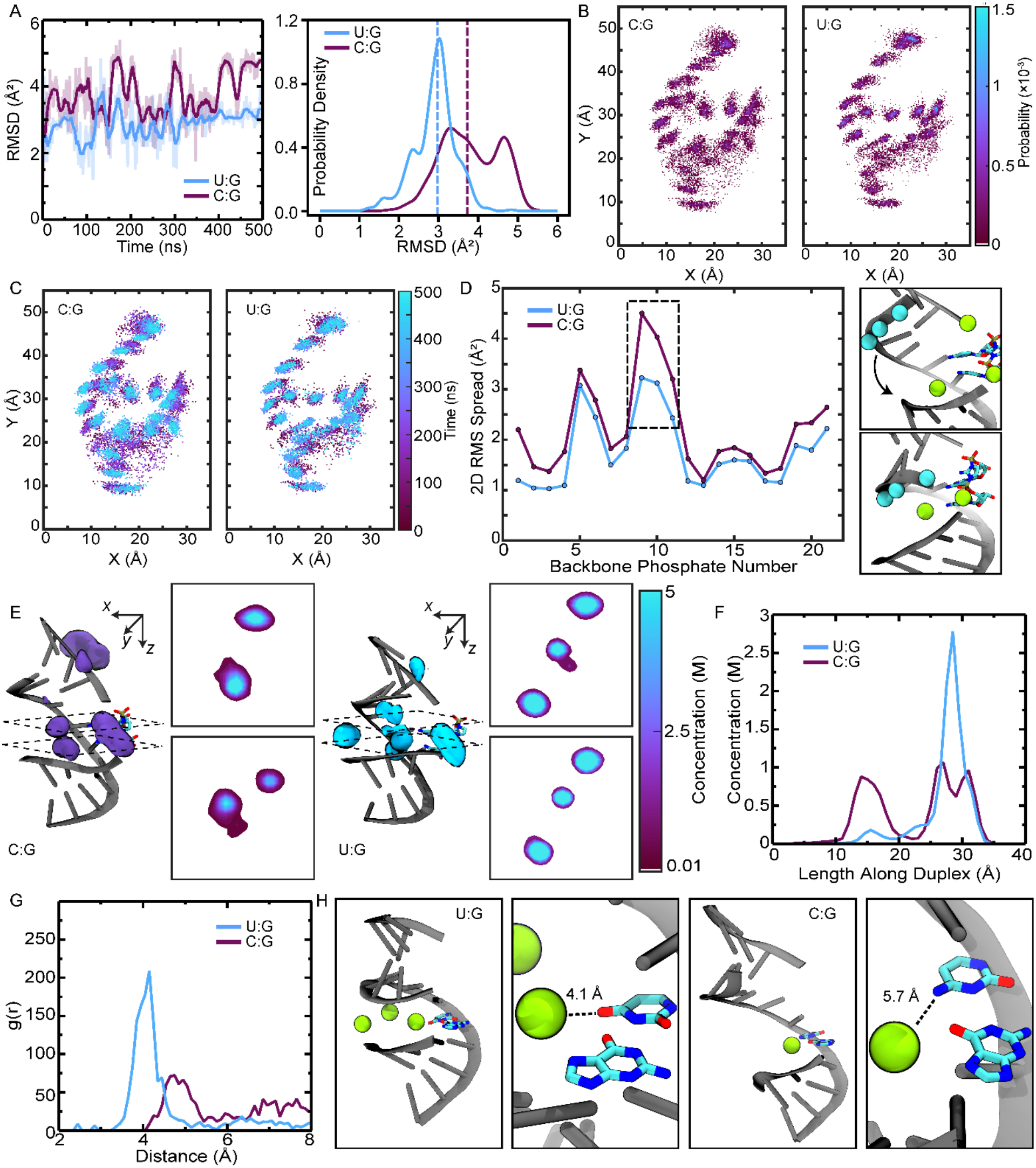
MD simulations showing that Mg^2+^ binding stabilizes the structure of the U:G duplex. **(A)** RMSD of the nucleic acid backbone, excluding the terminal nucleotides, of the C:G and U:G systems (left panel) and a histogram of the raw data (right panel). Dashed lines indicate median values, showing the higher RMSD and dynamics of the C:G duplex. The coordinates of the backbone phosphate atoms in the C:G and U:G systems are shown throughout the simulation projected onto the *x*-*y* plane after alignment of the duplex along the *z*-axis colored by probability density **(B)** and by simulation timestep **(C)**. U:G exhibits tighter clustering of backbone phosphate atoms during the simulation. **(D)** The spread of each phosphate backbone atom quantified by measuring the 2D RMSD in the *x*-*y* plane. While C:G and U:G exhibit a similar pattern in backbone dynamics, C:G had a higher RMSD and thus increased dynamics at each backbone location. The three phosphate atoms shown in the dashed box correspond to the motion shown in the molecular figures on the right, corresponding to the closing of the 3ʹ-terminus of the template on the backbone of the 3ʹ end of the primer. Blue spheres correspond to the phosphate atoms in the dashed box, and Mg^2+^ atoms are shown in yellow spheres. **(E)** The average Mg^2+^ density was quantified over the course of the simulation after alignment of the RNA duplex for C:G and U:G, with two slices in the *x*-*y* plane at the reaction center shown at the right. The U:G system exhibits an additional Mg^2+^ coordination site relative to the C:G system. **(F)** The Mg^2+^ density was quantified along the *z*-axis, showing a strong density peak for U:G at the location corresponding to the reaction center. **(G)** Radial distribution function between the C2-oxygen in the uracil of U:G or the C2-nitrogen in the cytosine of C:G and Mg^2+^ ions. U:G exhibits a strong peak corresponding to an outer sphere interaction, while C:G exhibits a weaker peak that corresponds to an indirect interaction where Mg^2+^ is coordinated by the 3ʹ-primer guanosine **(H)**.

To characterize the role of Mg²⁺ in duplex dynamics, its average positional density was calculated throughout the simulations (Figure 8E). Both systems exhibited strong Mg²⁺ clustering at the reaction center and in the major groove. However, the U:G system contained an additional binding site that produced substantially greater Mg²⁺ density along the central duplex axis (Figure 8E–F). Consistent with this observation, radial distribution functions revealed a strong peak at ∼4.1 Å between Mg²⁺ and the uracil C2-oxygen in the U:G pair, indicative of an outer-sphere interaction, compared with a weaker peak at ∼4.9 Å for the corresponding cytosine C2-nitrogen in C:G (Figure 8G). This enhanced Mg²⁺ interaction may promote duplex compaction by screening electrostatic repulsion between the primer and template backbones (Figure 8H). Even in the protonated U:G system, where the reaction center becomes less stable relative to the deprotonated U:G system, this Mg^2+^-uracil outer sphere interaction facilitates the formation of a tighter U:G wobble pair (Supplementary Figure S17). Thus, despite broadly similar reaction-center stability and geometry, enhanced Mg²⁺ binding into the U:G pair may stabilize the closed, catalytically favorable duplex conformation and contribute to its increased reaction rate. Similar effects have been observed in ribozymes, where stabilization of the catalytic core increases the population of active conformations (53).

## DISCUSSION

The stalling of primer extension after a mismatch can only affect the effective error rate for genomic replication if primer strands that have been more accurately extended reenter the replication cycle before primer strands with more mismatches are completed. Since stalling is simply a slowing of primer extension after a mismatch, all strands will eventually be fully extended given sufficient time.

The average stalling factor (S_ave_, Equation 2) describes how much faster on average accurate replication proceeds compared to stalled replication. S_ave_ accounts for the stalling factor of all 12 mismatches. To calculate this quantity, the measured stalling factors need to be weighted by the frequency of occurrence of a mismatch during non-enzymatic replication. This normalization was done using previous sequencing experiments of non-enzymatic primer extension on fully randomized templates (10). Mismatches that are highly stalled, such as C:C, are relatively infrequent whereas low stalling factor mismatches such as G:U are overrepresented in sequencing experiments. Therefore, mismatches of G:U and A:G are weighted more heavily when calculating the average stalling factor. The high frequency and low stalling of certain mismatches could potentially be correlated through the stability of the terminal base pair.

As is the case with individual stalling factors, average stalling depends on substrate concentration. At 10 mM of C*C bridged dinucleotide substrate, we calculated S_ave_ to be 13, which is an order of magnitude smaller than previously found for activated monomers extending on 3′-amino primers (21). Assuming a best-case scenario in terms of fidelity (µ=0.06, r=e), an average stalling factor of 13 extends the maximum genome length from 17 to 23 nucleotides (10). The respective maximum lengths are calculated using Equations 1 and 2.

Since activated dinucleotides are closer to saturation at 10 mM, we also considered how the modified error threshold changes at lower substrate concentrations. At 0.1 mM substrate concentration, the extension rates lead to an average stalling factor of 63. Keeping all other parameters constant, this increases the error threshold from 17 nucleotides to 37 nucleotides. At this length threshold, the emergence, replication, and evolution of functional ribozymes becomes plausible. Thus, the impact of stalling on the error threshold would depend on the availability and concentration of substrates.

Replication of information is necessary for life to emerge out of an RNA world. Functional sequences that originate from random, non-templated polymerization would eventually go extinct as mutations accumulate across successive rounds of replication (12, 15, 54). Post-mismatch stalling, being an unavoidable consequence of terminal mismatches, likely played a crucial role in avoiding the error catastrophe. Since copying times are longer for primers with errors, strands that are accurately copied can undergo more rounds of replication for every cycle of stalled replication. Additionally, stalled primers have a higher chance of degrading before completing a replication cycle, which could be another means for the stalling effect to eliminate mutations from a population.

The 2-aminoimidazolium bridged dinucleotides used in this study were demonstrated to result in lower stalling factors compared with imidazole activated monomers that were previously tested (21). The variation in the stalling factors between the two studies could be due to several differences in the reaction constructs. Nevertheless, the stalling factors that were measured for C*C substrates could have led to a significant increase from 17 to 37 nucleotides in the maximum genome length that can be copied.

In addition to lower overall stalling compared to 3’-amino DNA, RNA mismatches display a wide range of stalling factors. Guanine mismatches that lead to relatively low K_m_ values experience a lower degree of stalling compared to the rest of the mismatches. Mismatches such as G:U and A:G have low stalling factors while also being frequent mismatches. The differing levels of stalling could potentially have an impact on sequence biases, since some mismatches occur more frequently and are less stalled than others (10, 55).

The U:G mismatch was shown to extend faster than any other base pair combination including terminal Watson-Crick pairs. Faster extension of a mismatch over WC pairs is expected to decrease the average stalling factor which would be detrimental to overall copying fidelity.

However, the wobble pair constitutes many useful structures in both biological RNA, and *in vitro* selected ribozymes (48, 56–58). It is plausible that this feature of U:G mismatches allowed the rapid incorporation of the wobble pair into RNA sequences to increase structural diversity within the population, and to accelerate the emergence of novel ribozymes and functions in an RNA world.

In addition to these kinetic experiments, the rate enhancement following U:G was further corroborated by previous sequencing experiments conducted by Duzdevich et al (10). Although the U:G mismatch made up only 8% of all mismatches, it constituted up to 33% of all internal mismatches, i.e. cases in which primer extension continued past the mismatch (reproduced as Figure S18). Since this experiment was carried out with a fully randomized template, it is consistent with the high reactivity of a terminal U:G mismatch being independent of the flanking sequence.

The sequencing experiments also revealed primer extensions continuing past the remaining 11 mismatches. However, the fraction of extended mismatches in the sequencing experiments did not fully correlate with the stalling factors that were measured in this study. One striking example is the A:G mismatch (T:P). Our current experiments show that A:G is one of the least stalled mismatches (S ∼ 5), and the sequencing experiments indicate A:G to be the most common mismatch. Despite this, A:G is strongly underrepresented among internal mismatches. In contrast, the A:C and C:C mismatches, two pairs that were shown to have high stalling factors, were shown to be overrepresented in cases where primer extension continued after the mismatch (Figure S18 dataset iii). One possible explanation for this is the low sequence count for stalled primers that extended past the mismatch (n=355). Due to the stalling effect, ∼97% of the mismatches are terminal. The sample size of internal mismatches that make up the remaining 3% is therefore small and prone to stochastic fluctuations.

The results presented here demonstrate a significant stalling effect after incorporation of mismatches in nonenzymatic primer extension. Future work, using time-dependent sequencing experiments on fully randomized templates, may reveal how copying fidelity improves due to the stalling effect with different substrates and sequence contexts. Our results also demonstrate that terminal mismatches lower the binding affinity of downstream substrates. In a diverse system, this property may allow accurately copied strands to outcompete terminally mismatched strands for substrates, demonstrating a clear potential benefit of stalling for replicating systems in an origin of life context.

## SUPPLEMENTARY DATA

Supplementary data are available at NAR online.

## ACKNOWLEDGEMENTS

We thank Dr. Daniel Duzdevich, Dr. Aman Agrawal, Dr. Aleksandar Radakovic, Dr. Ben Colville, Anmol Mishra, Yanfeng Xing, and the rest of the Szostak Lab members for helpful discussions and feedback.

## Author contributions

Orhan Acikgoz: Conceptualization [equal], Data curation [lead], Formal analysis [lead], Investigation [lead], Methodology [lead], Validation [lead], Visualization [equal], Writing—original draft [lead], Writing—review & editing [equal]. Collin Nisler: Conceptualization [supporting], Data curation [supporting], Formal analysis [supporting], Investigation [supporting], Methodology [supporting], Software [lead], Validation [supporting], Visualization [equal], Writing—original draft [supporting], Writing—review & editing [supporting]. Jahmyl

Essex: Data curation [supporting], Formal analysis [supporting], Investigation [supporting], Writing—review & editing [supporting]. Jack W. Szostak: Conceptualization [lead], Data curation [equal], Formal analysis [equal], Funding acquisition [lead], Investigation [equal], Project administration [lead], Resources [lead], Supervision [lead], Writing—original draft [equal], Writing—review & editing [lead].

## DATA AVAILABILITY

The uncropped gel images, quantification files, and processed data for the stalling kinetics are available in Zenodo at https://doi.org/10.5281/zenodo.25212227

