## Supplementary Information for "POST-MISMATCH STALLING SUPPRESSES ERRORS IN NONENZYMATIC RNA REPLICATION"

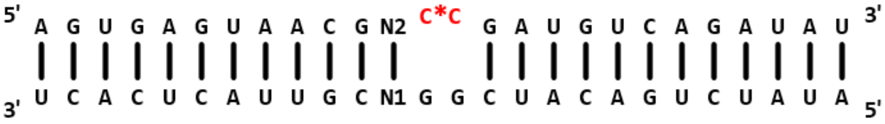


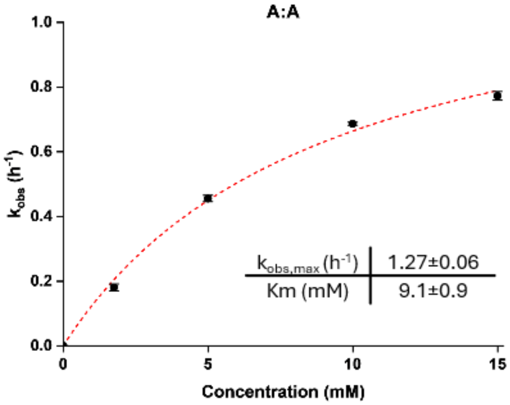


| | |
| --- | --- |
| $k_{obs,max}$ ($h^{-1}$) | 1.27±0.06 |
| Km (mM) | 9.1±0.9 |

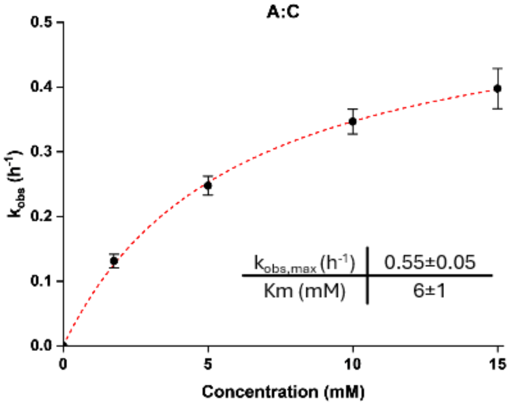


| | |
| --- | --- |
| $k_{obs,max}$ ($h^{-1}$) | 0.55±0.05 |
| Km (mM) | 6±1 |

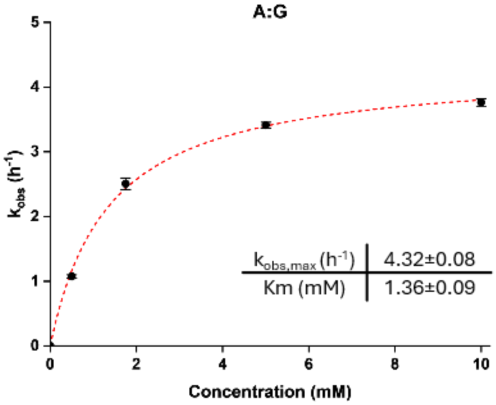


| | |
| --- | --- |
| $k_{obs,max}$ ($h^{-1}$) | 4.32±0.08 |
| Km (mM) | 1.36±0.09 |

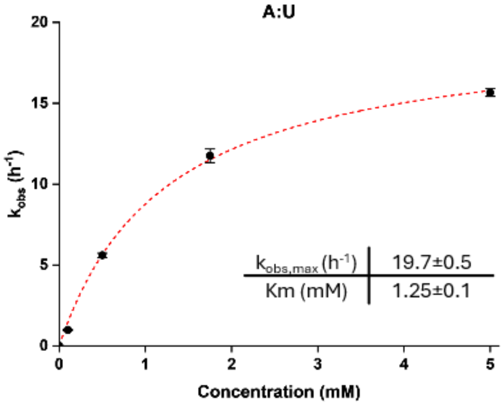


| | |
| --- | --- |
| $k_{obs,max}$ ($h^{-1}$) | 19.7±0.5 |
| Km (mM) | 1.25±0.1 |

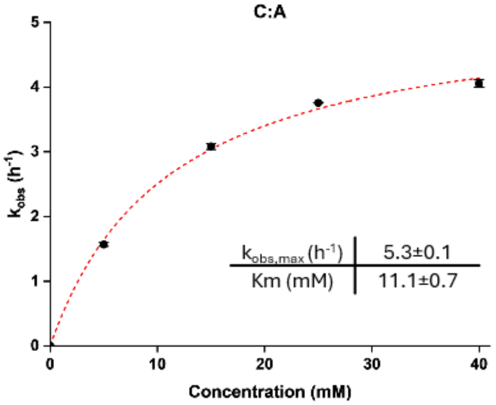


| | |
| --- | --- |
| $k_{obs,max}$ ($h^{-1}$) | 5.3±0.1 |
| Km (mM) | 11.1±0.7 |

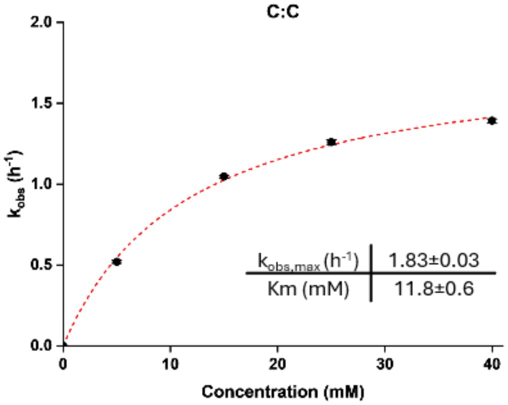


| | |
| --- | --- |
| $k_{obs,max}$ ($h^{-1}$) | 1.83±0.03 |
| Km (mM) | 11.8±0.6 |

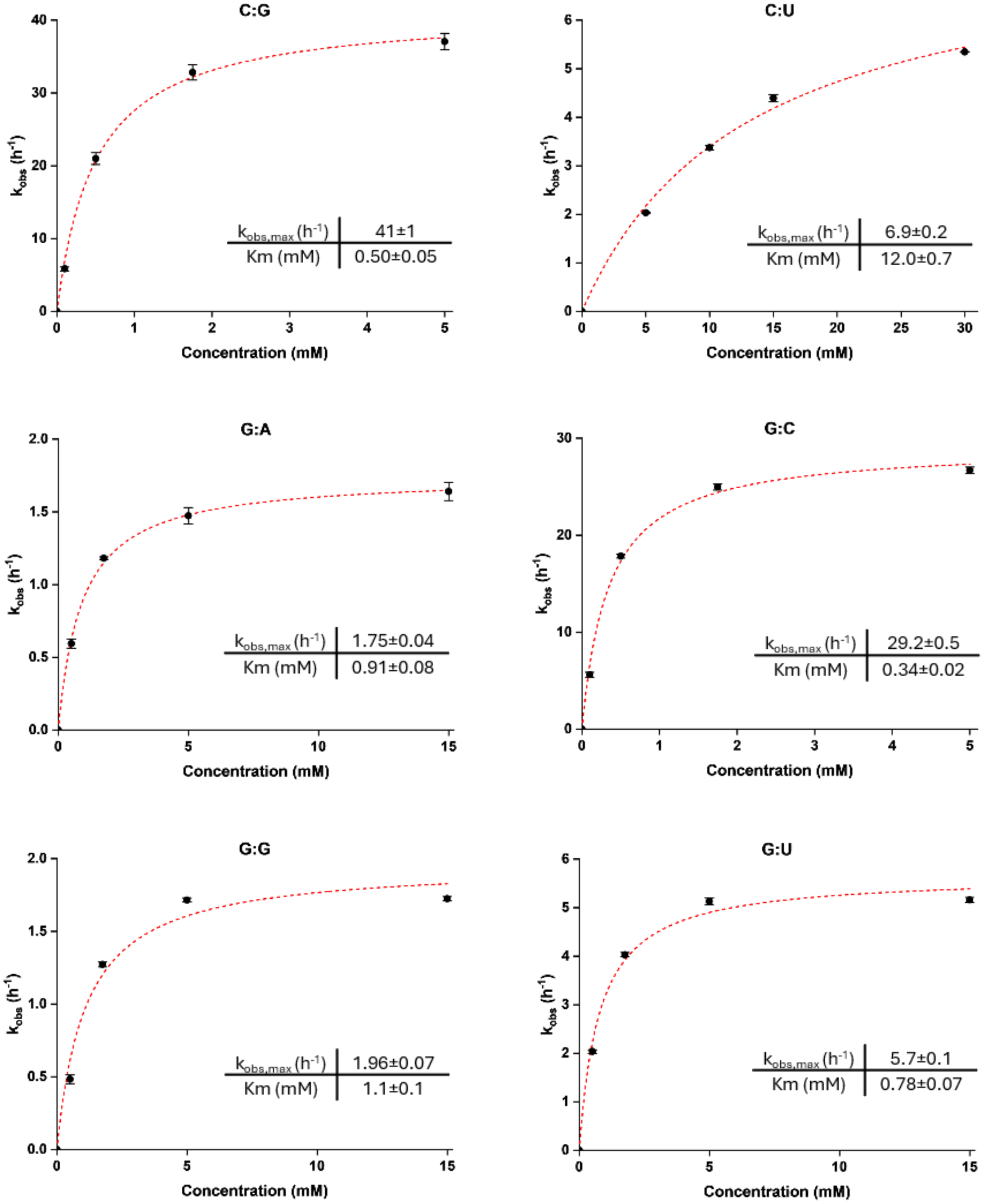

C:G
$k_{obs}$ $(h^{-1})$
0 10 20 30 40
0 1 2 3 4 5
Concentration (mM)
$k_{obs,max}$ $(h^{-1})$ 41±1
Km (mM) 0.50±0.05
C:U
$k_{obs}$ $(h^{-1})$
0 1 2 3 4 5 6
0 5 10 15 20 25 30
Concentration (mM)
$k_{obs,max}$ $(h^{-1})$ 6.9±0.2
Km (mM) 12.0±0.7
G:A
$k_{obs}$ $(h^{-1})$
0.0 0.5 1.0 1.5 2.0
0 5 10 15
Concentration (mM)
$k_{obs,max}$ $(h^{-1})$ 1.75±0.04
Km (mM) 0.91±0.08
G:C
$k_{obs}$ $(h^{-1})$
0 10 20 30
0 1 2 3 4 5
Concentration (mM)
$k_{obs,max}$ $(h^{-1})$ 29.2±0.5
Km (mM) 0.34±0.02
G:G
$k_{obs}$ $(h^{-1})$
0.0 0.5 1.0 1.5 2.0
0 5 10 15
Concentration (mM)
$k_{obs,max}$ $(h^{-1})$ 1.96±0.07
Km (mM) 1.1±0.1
G:U
$k_{obs}$ $(h^{-1})$
0 1 2 3 4 5 6
0 5 10 15
Concentration (mM)
$k_{obs,max}$ $(h^{-1})$ 5.7±0.1
Km (mM) 0.78±0.07

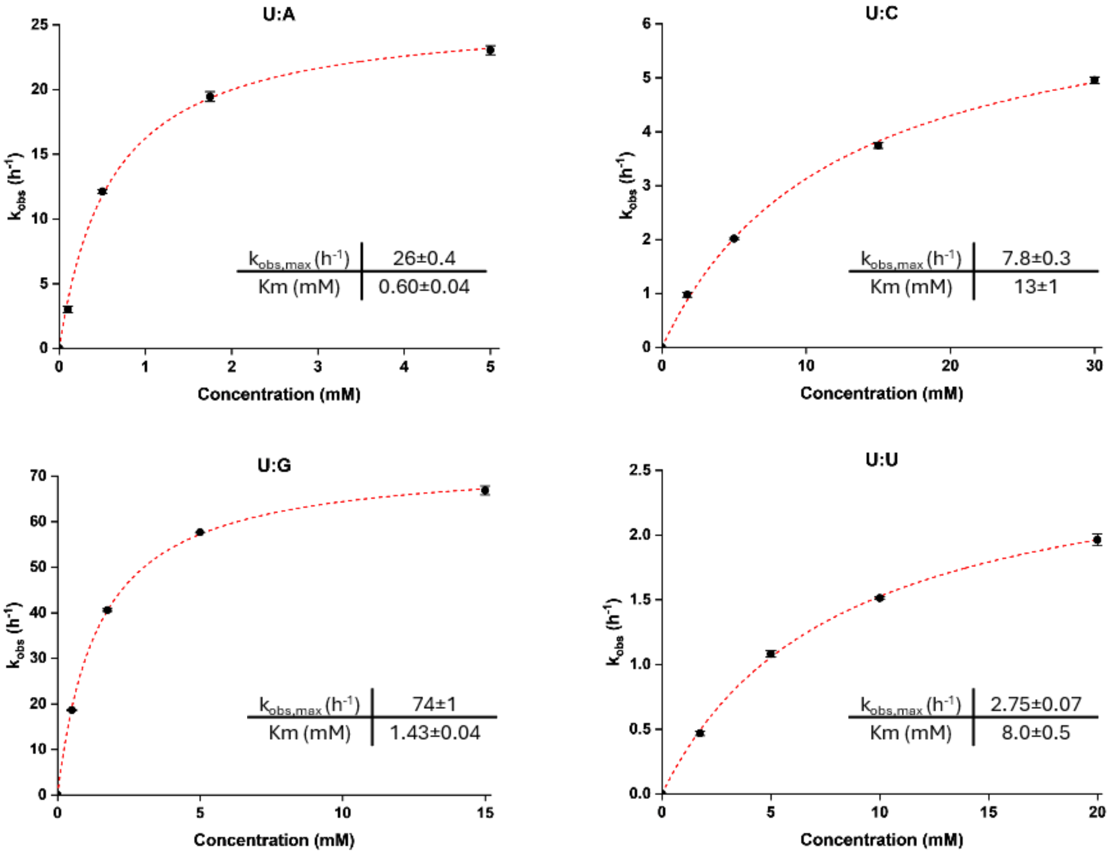


**Figure S1:** Michaelis-Menten plots and parameters for primer extension following the 16 base pair combinations (template: 3′-primer nucleotide). The experiments were conducted with the template-primer-substrate-helper complex shown at top, in 100 mM $MgCl_2$, 210 mM Tris-HCl (pH 8) and 10 mM NaCl. $k_{obs, max}$ and $K_m$ values are reported in $h^{-1}$ and mM respectively. The plots are labeled as N1:N2 (Template:Primer).

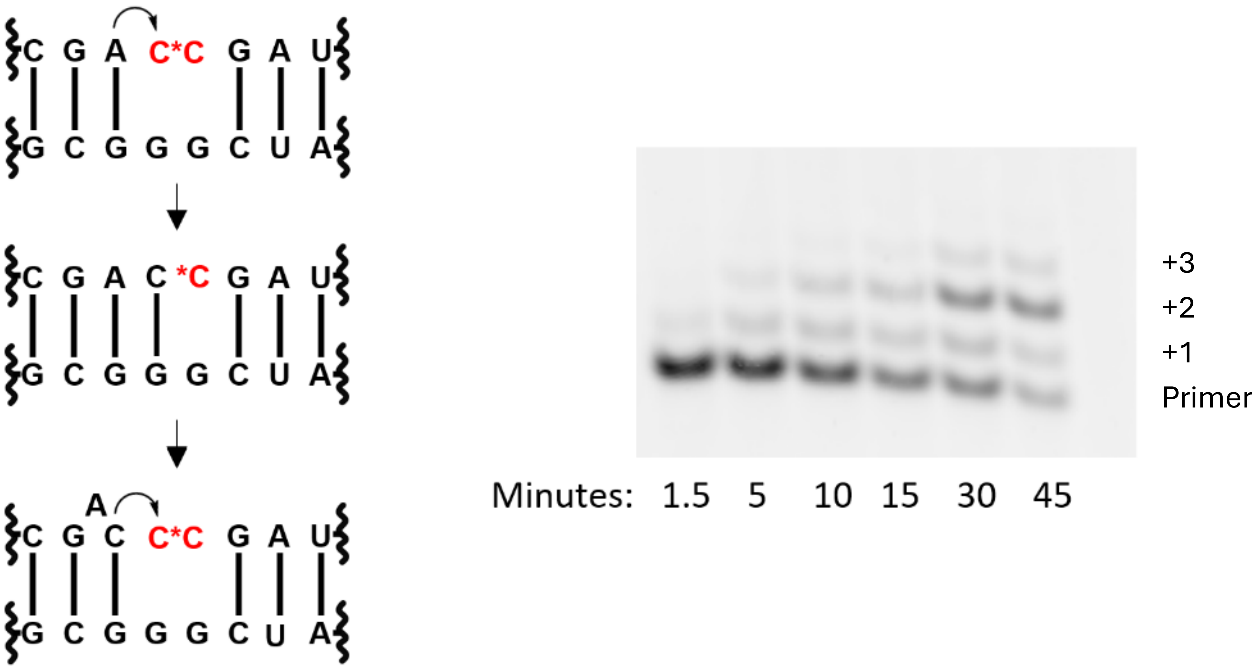



**Figure S2:** Hypothesized bulge formation after extending on a G:A mismatch. The intensity of the +2 band compared to +1 and +3 indicates that the loop forms after the first addition so that the dinucleotide substrate can bind the template. The C*C substrate can theoretically bind a single nucleotide gap, but the extension is expected to be much slower.

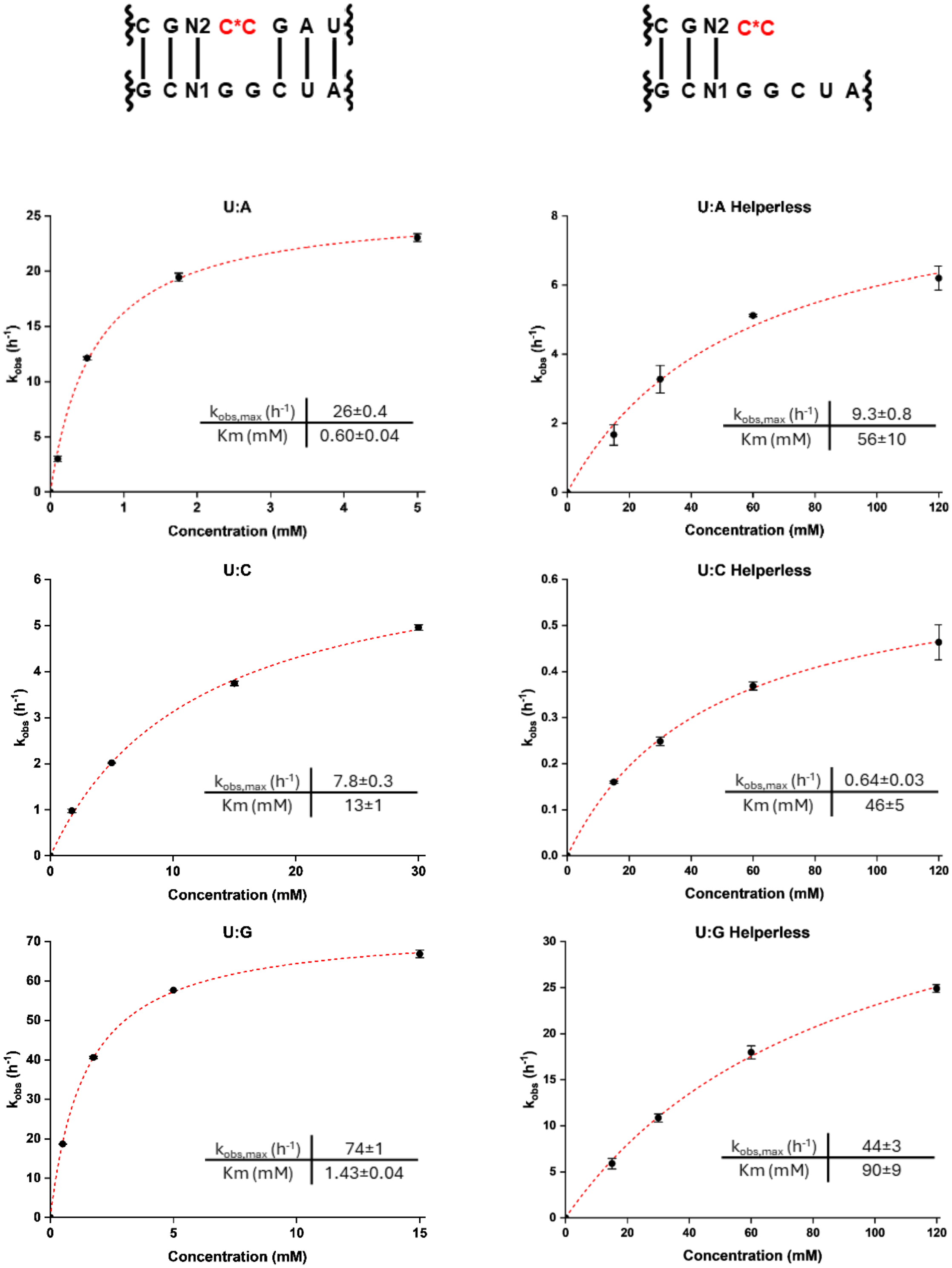


**Figure S3:** Michaelis-Menten plots for the terminal U:A, U:C, and U:G base pairs in the presence and absence of the helper oligonucleotide. Concentrations of buffers and other reaction conditions are as in Figure S1.

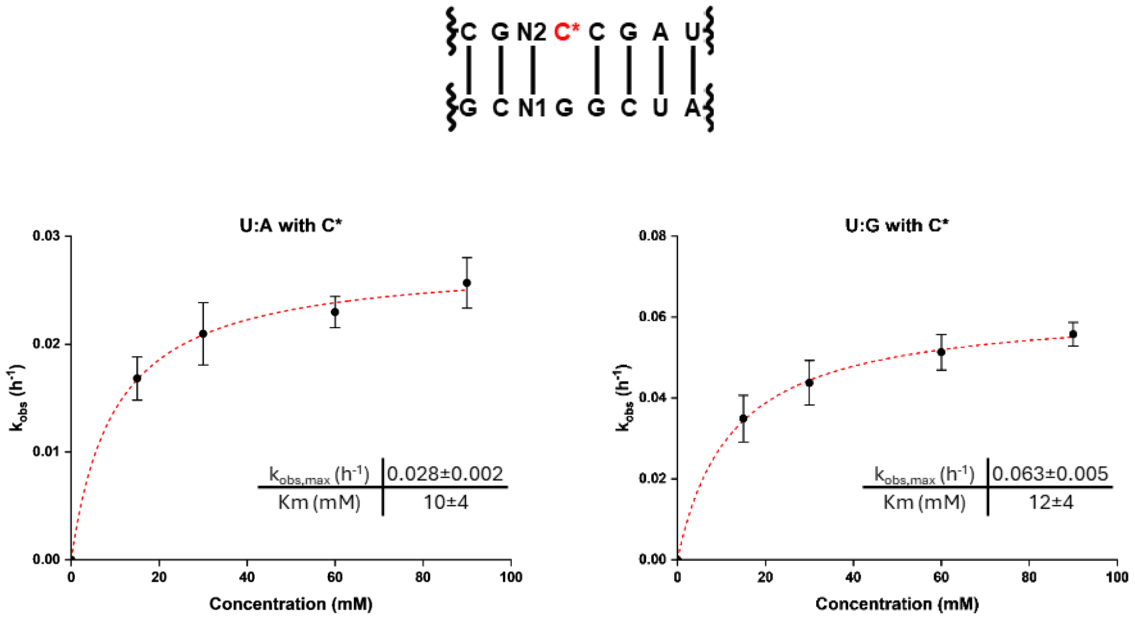



**Figure S4:** Michaelis-Menten plots for primer extension with cytosine phosphorimidazolide monomer after U:A and U:G base pairs. The helper oligo was extended to leave a one nucleotide gap for the monomer substrate. Cytosine was activated with imidazole to minimize in-situ formation of the bridged dinucleotide.

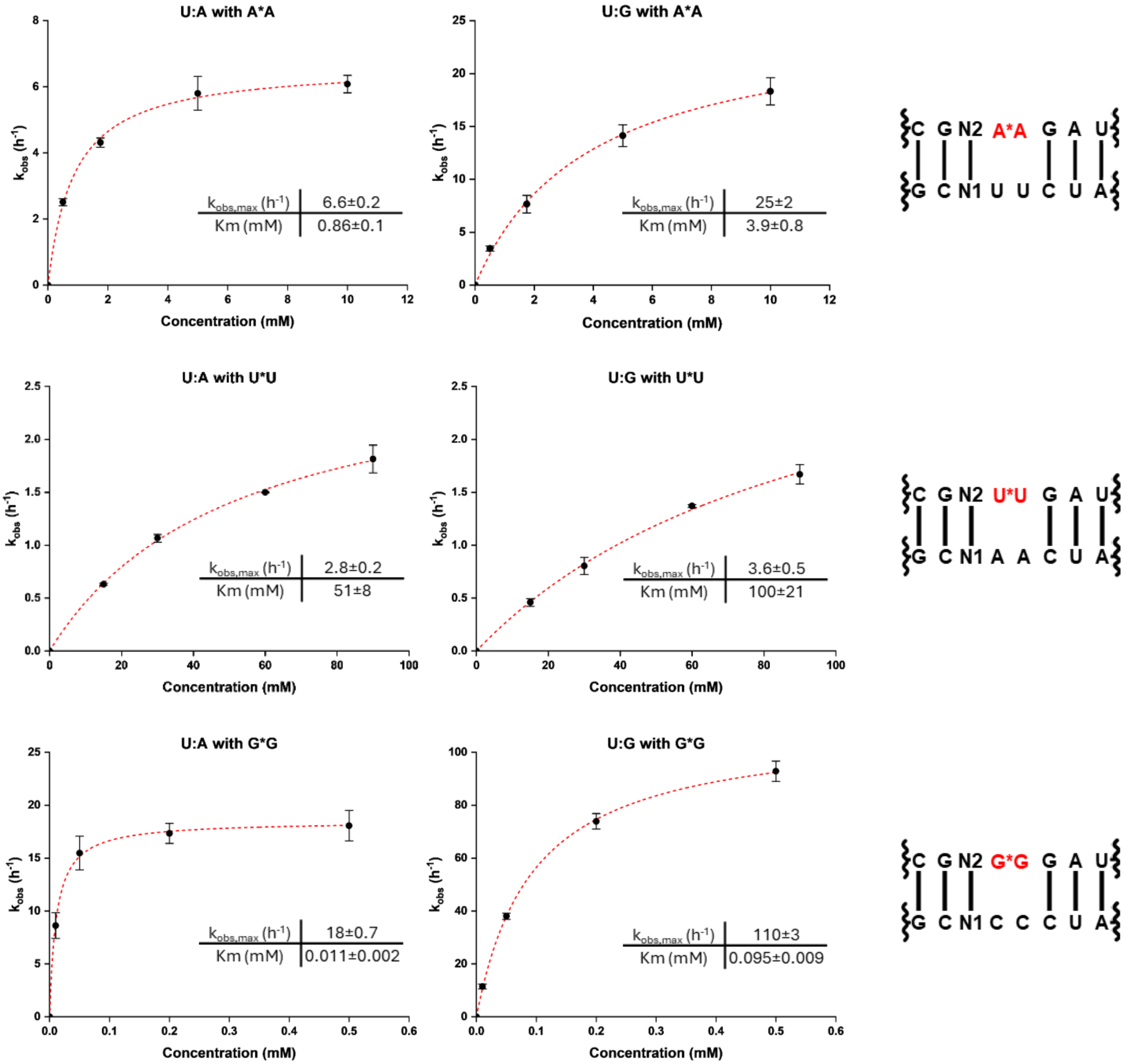


**Figure S5:** Michaelis-Menten parameters for the U:A and U:G pairs with three other homo-2AI-bridged-dinucleotide substrates.

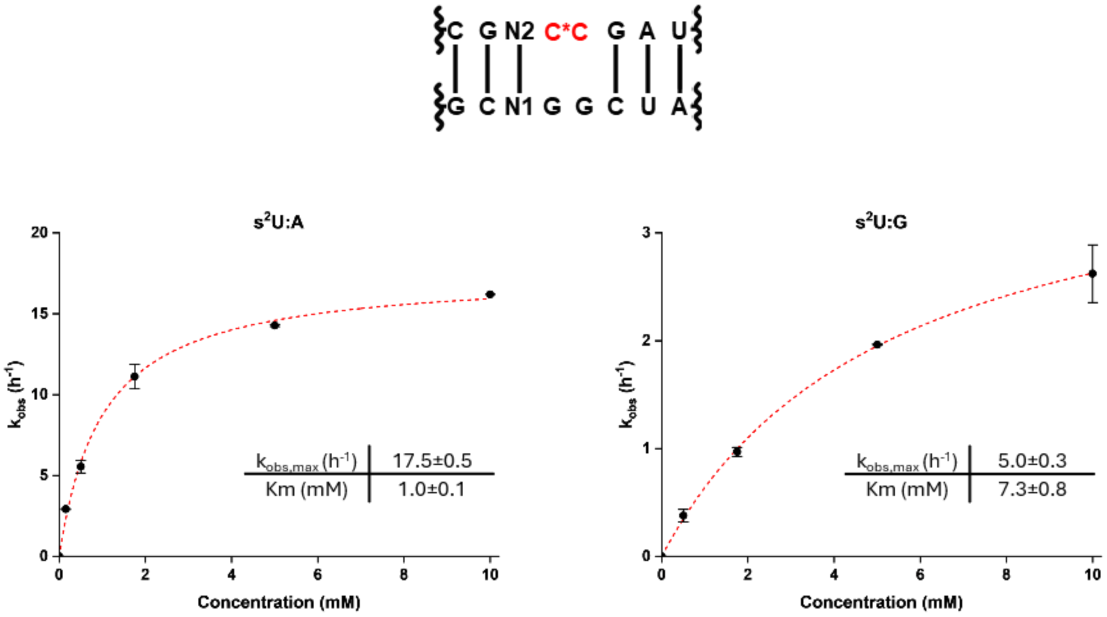



**Figure S6:** Michaelis-Menten plots for primer extension reactions following $s^2U:A$ and $s^2U:G$ base pairs (T:P). Construct and reaction conditions as in Figure 1.

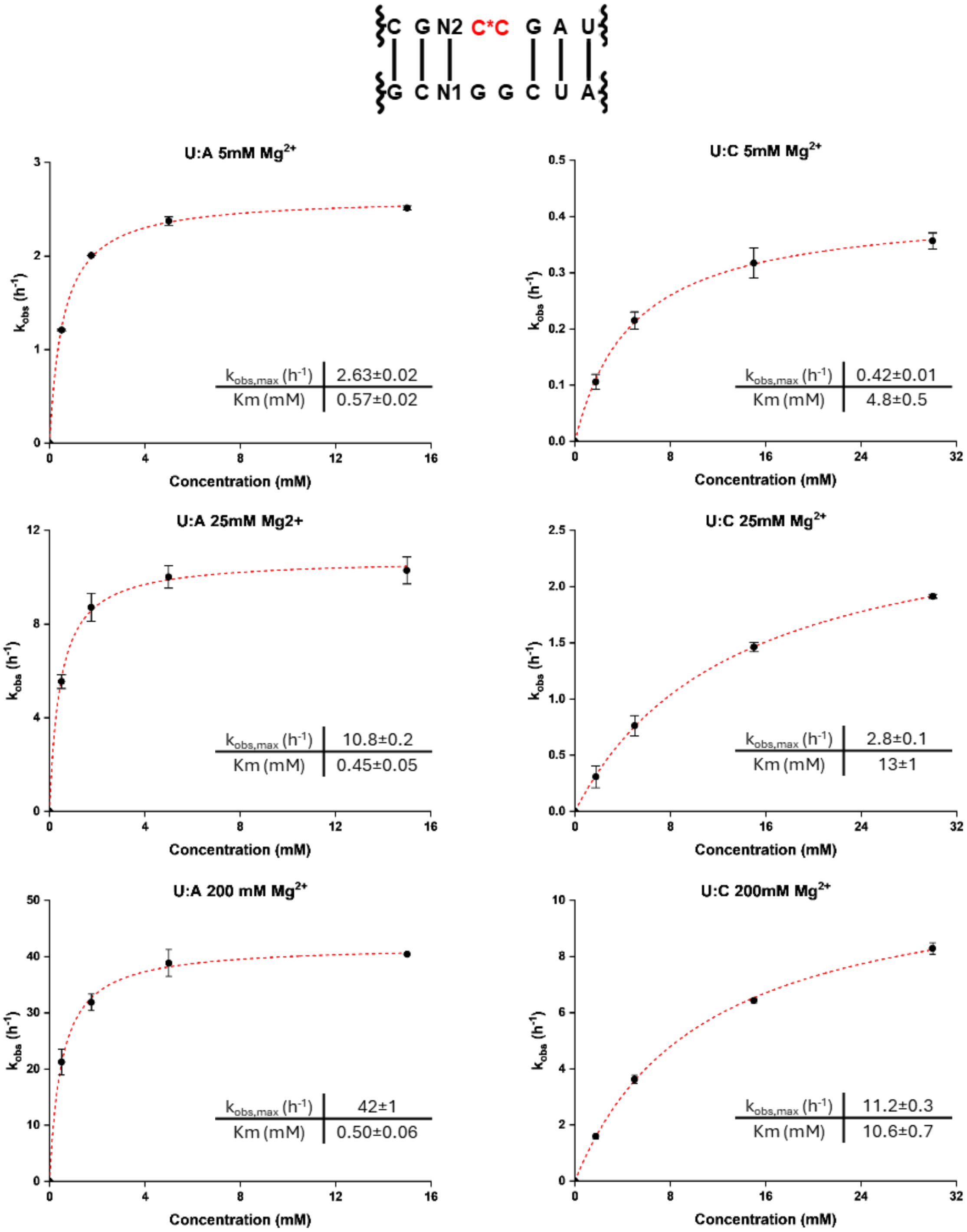



**Figure S7:** Michaelis-Menten plots and parameters for primer extension following a U:A pair or U:C mismatch, in varying $MgCl_2$ concentrations.

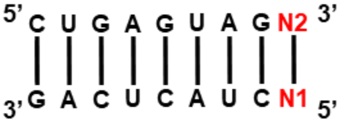

5' C U G A G U A G N2 3'
3' G A C U C A U C N1 5'


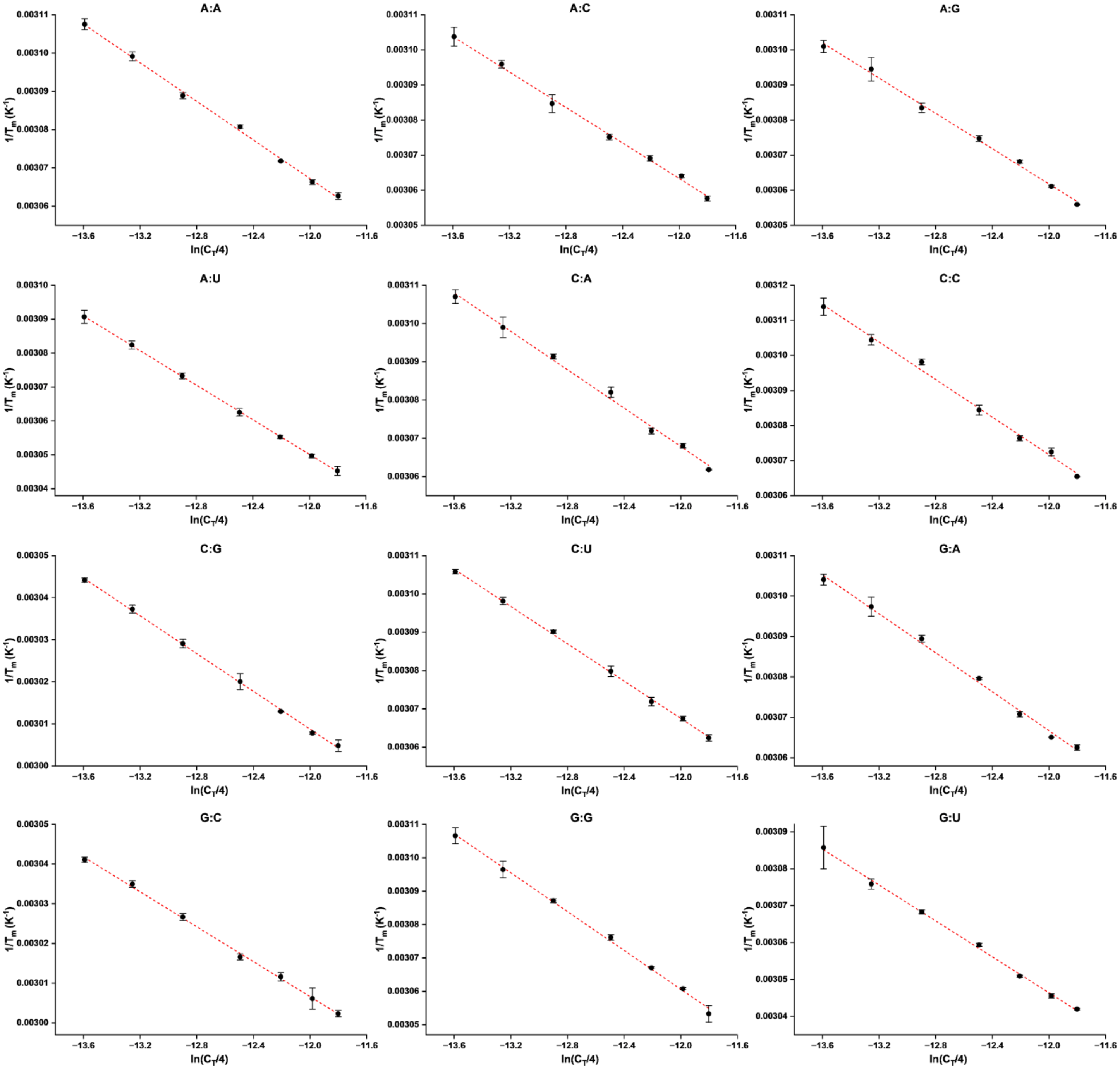

A:A
$1/T_m (K^{-1})$
0.00311
0.00310
0.00309
0.00308
0.00307
0.00306
−13.6 −13.2 −12.8 −12.4 −12.0 −11.6
$ln(C_T/4)$

A:C
$1/T_m (K^{-1})$
0.00311
0.00310
0.00309
0.00308
0.00307
0.00306
0.00305
−13.6 −13.2 −12.8 −12.4 −12.0 −11.6
$ln(C_T/4)$

A:G
$1/T_m (K^{-1})$
0.00311
0.00310
0.00309
0.00308
0.00307
0.00306
0.00305
−13.6 −13.2 −12.8 −12.4 −12.0 −11.6
$ln(C_T/4)$

A:U
$1/T_m (K^{-1})$
0.00310
0.00309
0.00308
0.00307
0.00306
0.00305
0.00304
−13.6 −13.2 −12.8 −12.4 −12.0 −11.6
$ln(C_T/4)$

C:A
$1/T_m (K^{-1})$
0.00311
0.00310
0.00309
0.00308
0.00307
0.00306
−13.6 −13.2 −12.8 −12.4 −12.0 −11.6
$ln(C_T/4)$

C:C
$1/T_m (K^{-1})$
0.00312
0.00311
0.00310
0.00309
0.00308
0.00307
0.00306
−13.6 −13.2 −12.8 −12.4 −12.0 −11.6
$ln(C_T/4)$

C:G
$1/T_m (K^{-1})$
0.00305
0.00304
0.00303
0.00302
0.00301
0.00300
−13.6 −13.2 −12.8 −12.4 −12.0 −11.6
$ln(C_T/4)$

C:U
$1/T_m (K^{-1})$
0.00311
0.00310
0.00309
0.00308
0.00307
0.00306
−13.6 −13.2 −12.8 −12.4 −12.0 −11.6
$ln(C_T/4)$

G:A
$1/T_m (K^{-1})$
0.00311
0.00310
0.00309
0.00308
0.00307
0.00306
−13.6 −13.2 −12.8 −12.4 −12.0 −11.6
$ln(C_T/4)$

G:C
$1/T_m (K^{-1})$
0.00305
0.00304
0.00303
0.00302
0.00301
0.00300
−13.6 −13.2 −12.8 −12.4 −12.0 −11.6
$ln(C_T/4)$

G:G
$1/T_m (K^{-1})$
0.00311
0.00310
0.00309
0.00308
0.00307
0.00306
0.00305
−13.6 −13.2 −12.8 −12.4 −12.0 −11.6
$ln(C_T/4)$

G:U
$1/T_m (K^{-1})$
0.00309
0.00308
0.00307
0.00306
0.00305
0.00304
−13.6 −13.2 −12.8 −12.4 −12.0 −11.6
$ln(C_T/4)$

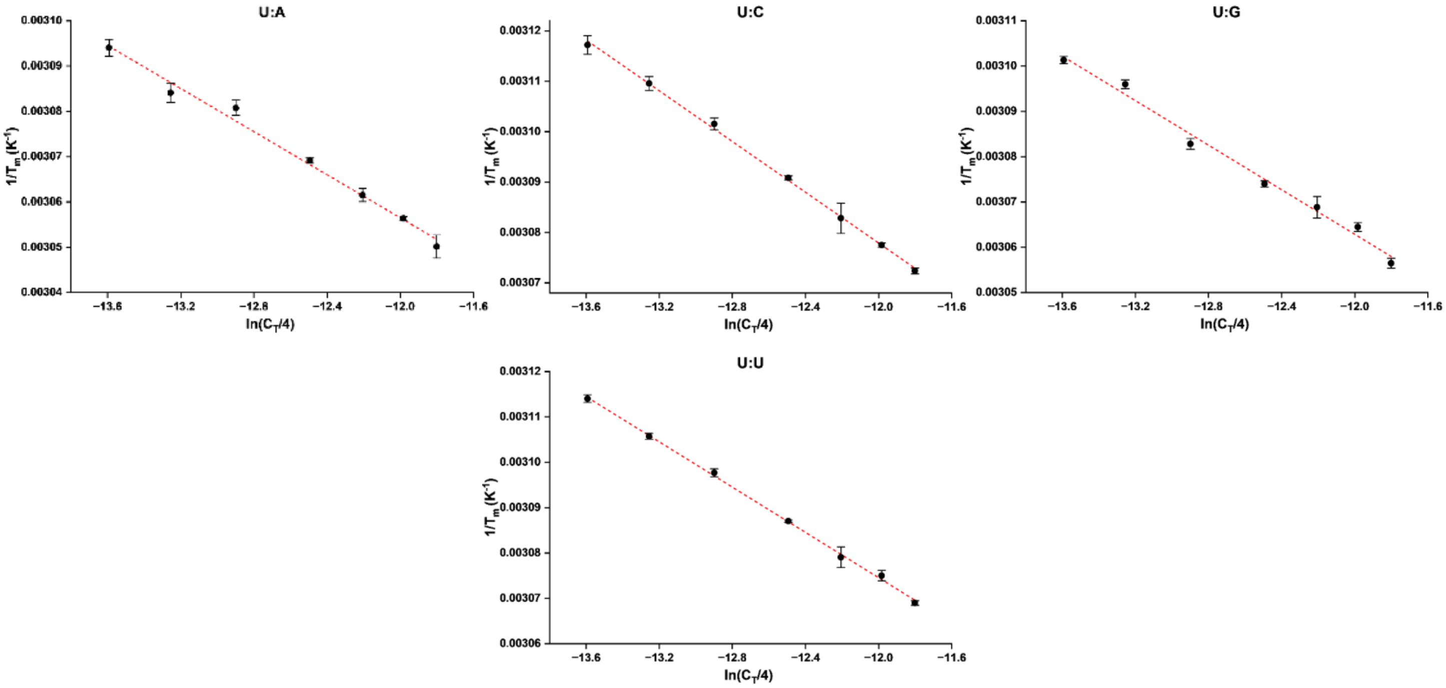



**Figure S8:** Van't Hoff plots for the RNA melting experiments for oligonucleotides with terminal mismatches. The slope and intercept of the $1/T_m$ vs $\ln(C_T/4)$ plots were used to calculate the thermodynamic parameters $\Delta H$, $\Delta S$, and $\Delta G$. Each datapoint corresponds to an experiment with a total RNA concentration of 5, 7, 10, 15, 20, 25 or 30 µM. Datapoints were derived from averaging four heating and cooling cycles for each experiment, and error bars were calculated from the standard error of the four cycles.

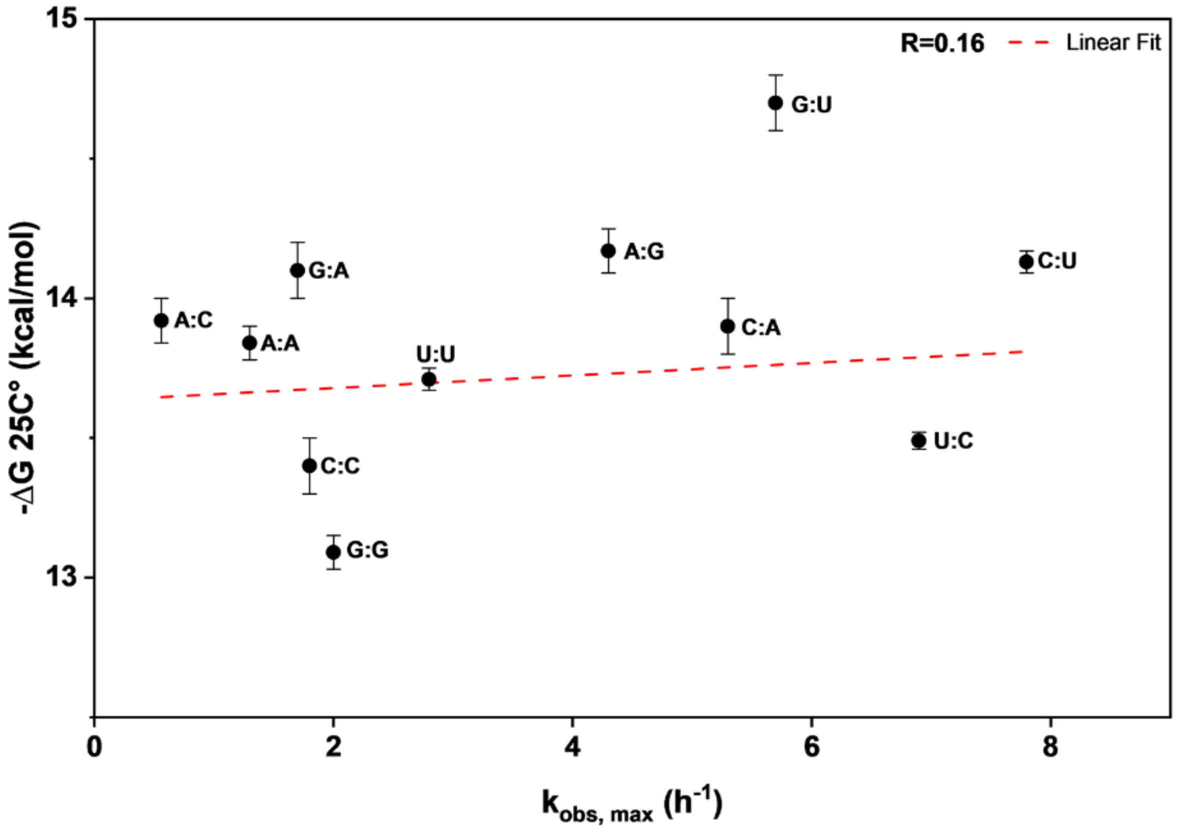


**Figure S9:** Linear regression analysis of the rate of primer extension at saturating substrate, following each mismatch (Figure 1) versus the measured stability of the mismatched base pairs (Table 1). The rate enhanced U:G mismatch was excluded from the analysis.

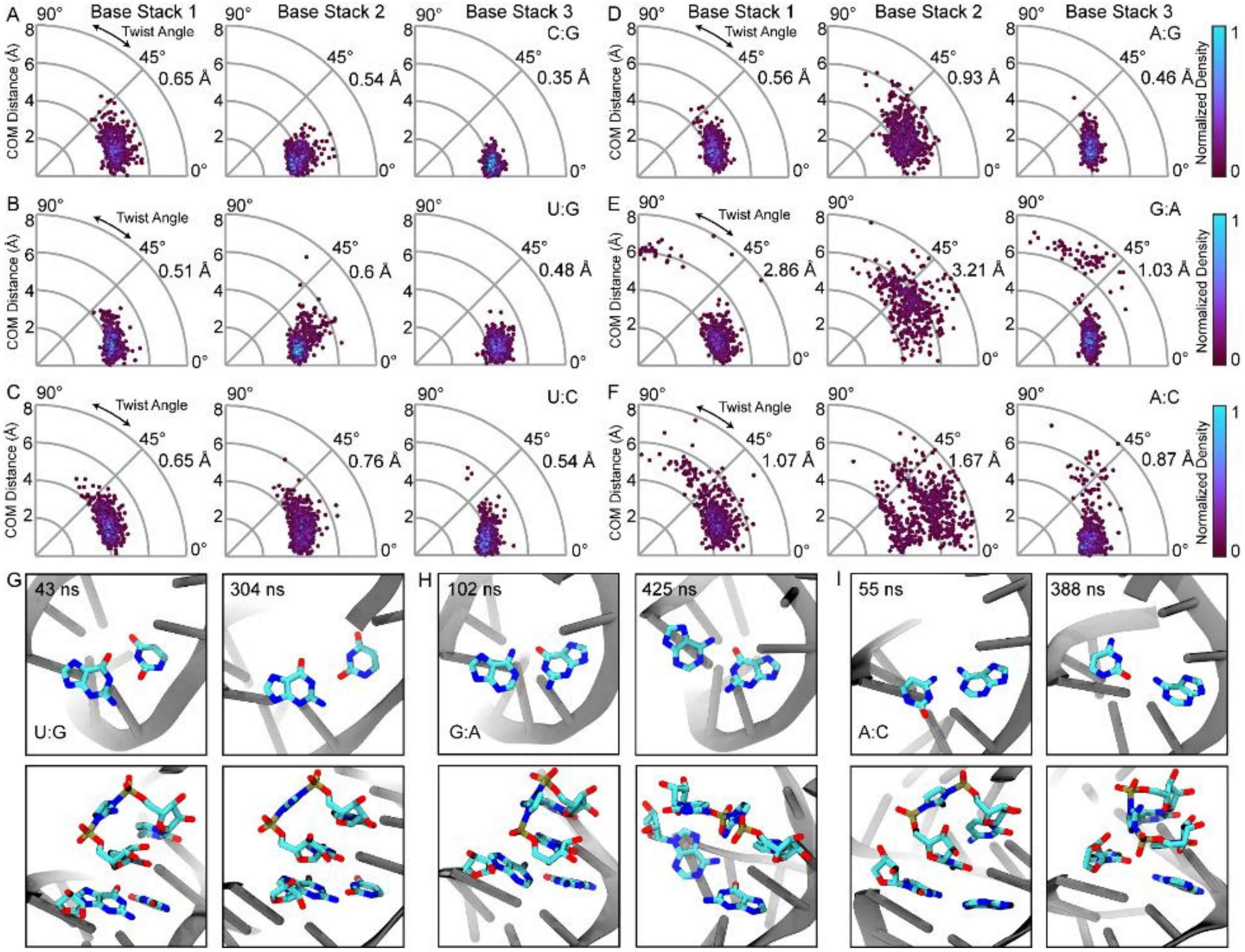


**Figure S10**: The base stacking stability correlates with reaction rate in systems where the primer 3′-OH is protonated. **(A-F)** The angle between the planes of the stacked nucleobases is plotted against the center of mass distance between the stacked bases for BS 1, BS 2, and BS 3 (left, center, and right panel) for the indicated systems. Each data point is a frame of the simulation, and the number indicates the average distance of the cluster from the centroid. **(G)** Structure of the U:G mismatch is shown at the indicated time point, with the mismatch shown from the top (top panels) and the side (bottom panels), showing two distinct conformational states. **(H)** Structure of the G:A mismatch is shown at the indicated time point, with the mismatch shown from the top (top panels) and the side (bottom panels), showing the unbinding of the 2AI dimer due to steric strain imposed by the mismatch. **(I)** Structure of the A:C mismatch is shown at the indicated time point, with the mismatch shown from the top (top panels) and the side (bottom panels), showing the preferred interaction adopted by the mismatch that causes a loss of the stacking interaction with the 2AI bridged dinucleotide.

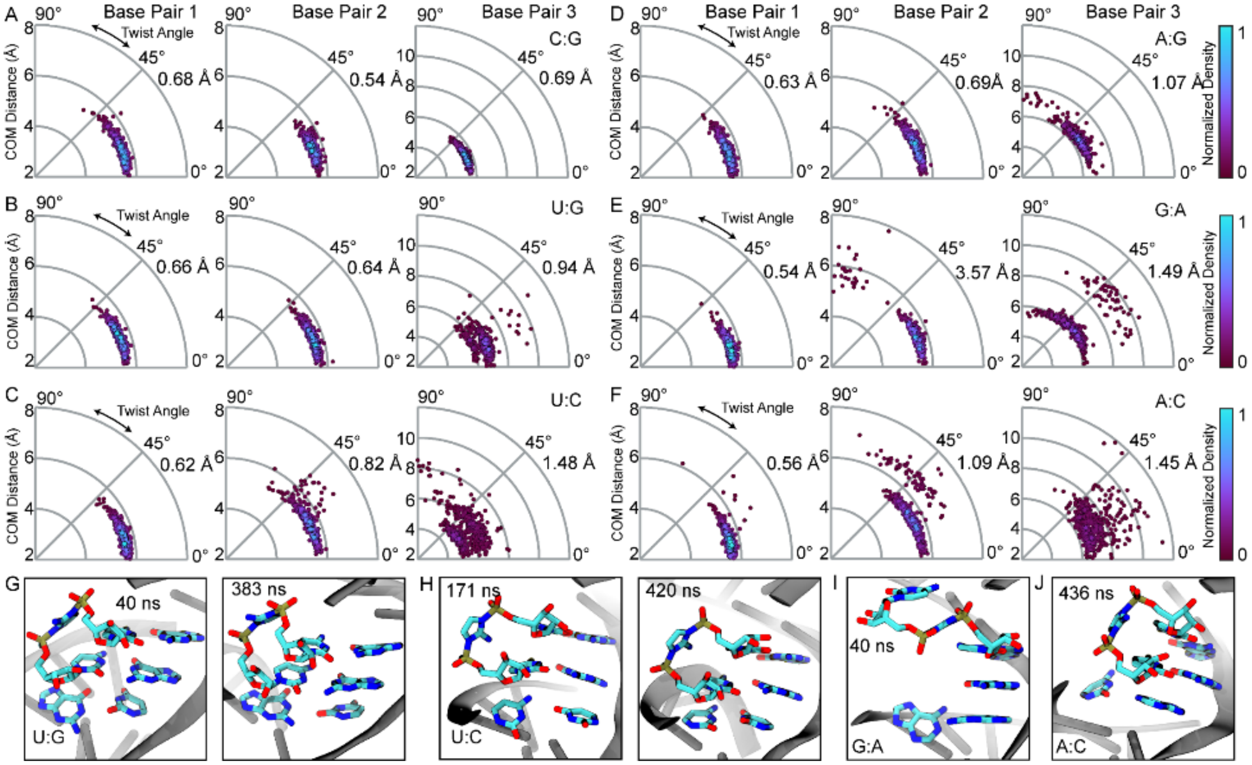



**Figure S11:** The base pairing stability correlates with reaction rate in systems where the primer 3′-OH is protonated. **(A-F)** The angle between the planes of the paired nucleobases is plotted against the center of mass distance between the paired bases for BP 1, BP 2, and BP 3 (left, center, and right panel) for the indicated systems. Each data point is a frame of the simulation, and the number indicates the average distance of the cluster from the centroid. **(G)** Structure of the U:G mismatch is shown at the indicated time point, showing the structural source of the two different populations in BP 3 corresponding to a closer interaction involving two hydrogen bonds (left panel) and an interaction involving one hydrogen bond (right panel). **(H)** Structure of the U:C mismatch is shown at the indicated time point, showing the structural source of the two different populations in BP 3 corresponding to an interaction involving one hydrogen bond (left panel) and a closer interaction involving two hydrogen bonds (right panel). **(I)** Structure of the G:A mismatch showing the strained conformation adopted by the mismatch that causes a loss of the base pair interaction between the 2AI-bridged dimer and the template. **(J)** Structure of the A:C mismatch showing the strained conformation that induces a transient loss of interaction in the BP 2, resulting in two distinct populations (middle panel).

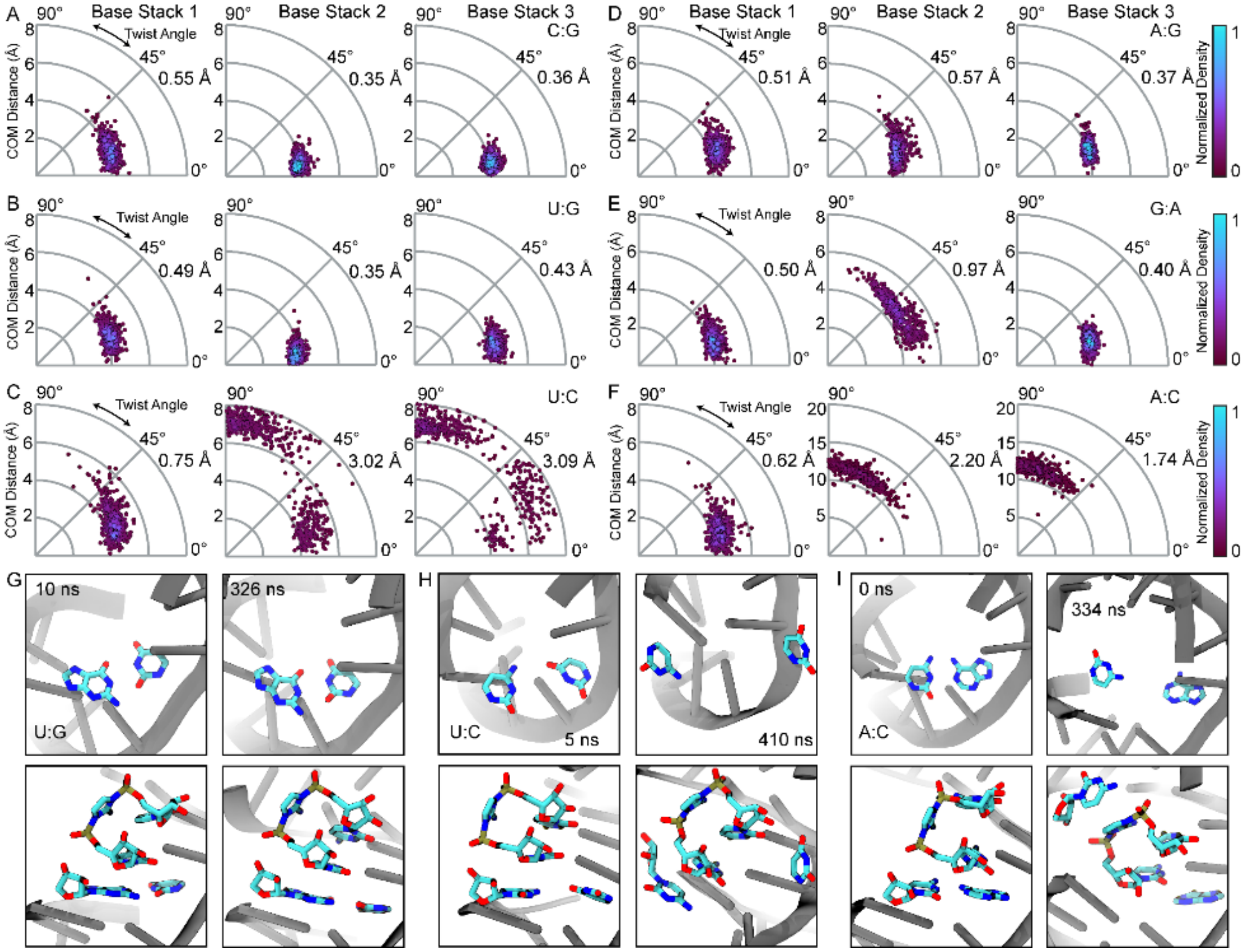



**Figure S12:** The base stacking stability correlates with reaction rate in systems where the primer 3′-hydroxyl is deprotonated. **(A-F)** The angle between the planes of the stacked nucleobases is plotted against the center of mass distance between the stacked bases for BS 1, BS 2, and BS 3 (left, center, and right panel) for the indicated systems. Each data point is a frame of the simulation, and the number indicates the average distance of the cluster from the centroid. **(G)** Structure of the U:G mismatch is shown at the indicated time point, with the mismatch shown from the top (top panels) and the side (bottom panels). U:G-deprot was very stable during the entire simulation, with little deviation from the interaction shown. **(H)** Structure of the U:C mismatch is shown at the indicated time point, with the mismatch shown from the top (top panels) and the side (bottom panels). The strain of the misaligned mismatch results in unbinding. **(I)** Structure of the A:C mismatch is shown at the indicated time point, with the mismatch shown from the top (top panels) and the side (bottom panels). While the primer cytosine unbinds and flips out of the duplex, the associated template adenine remains inserted in the duplex through base stacking.

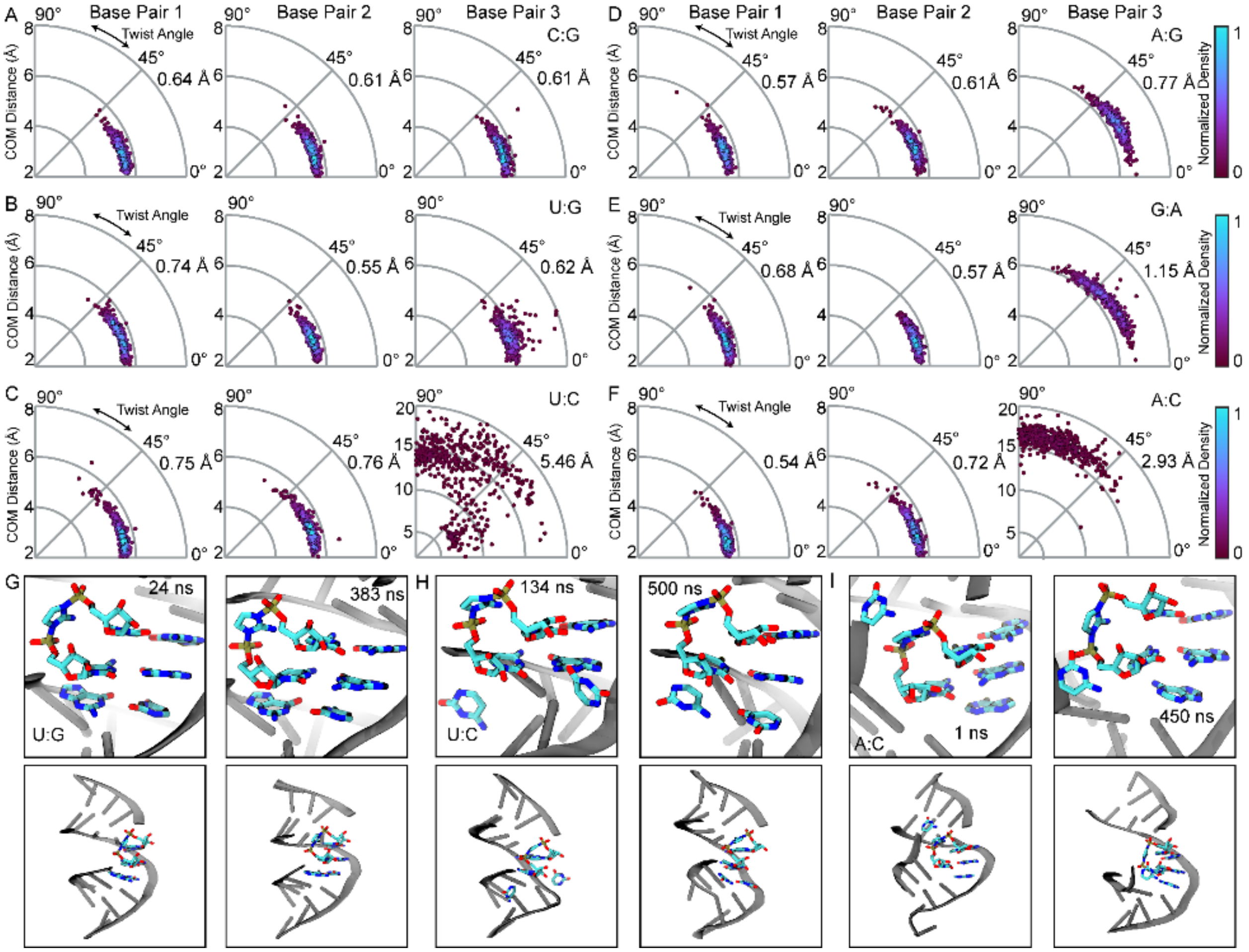



**Figure S13:** The base pairing stability correlates with reaction rate in systems where the primer 3′-hydroxyl is deprotonated. **(A-F)** The angle between the planes of the paired nucleobases is plotted against the center of mass distance between the paired bases for BP 1, BP 2, and BP 3 (left, center, and right panel) for the indicated systems. Each data point is a frame of the simulation, and the number indicates the average distance of the cluster from the centroid. **(G)** Structure of the U:G mismatch is shown at the indicated time point, with the reaction center shown at top and the entire duplex shown on the bottom panels. The U:G base pair was very stable during the entire simulation, with little structural deviation other than compression of the duplex. **(H)** Structure of the U:C mismatch is shown at the indicated time point, with the reaction center shown at top and the entire duplex shown on the bottom panels. After unbinding early in the simulation, the mismatch finds a stable bound conformation after rearrangement of the template uracil. **(I)** Structure of the A:C mismatch is shown at the indicated time point, with the reaction center shown at top and the entire duplex shown on the bottom panels. The strain and loss of the mismatch base pair resulted in a deformation in the duplex backbone.

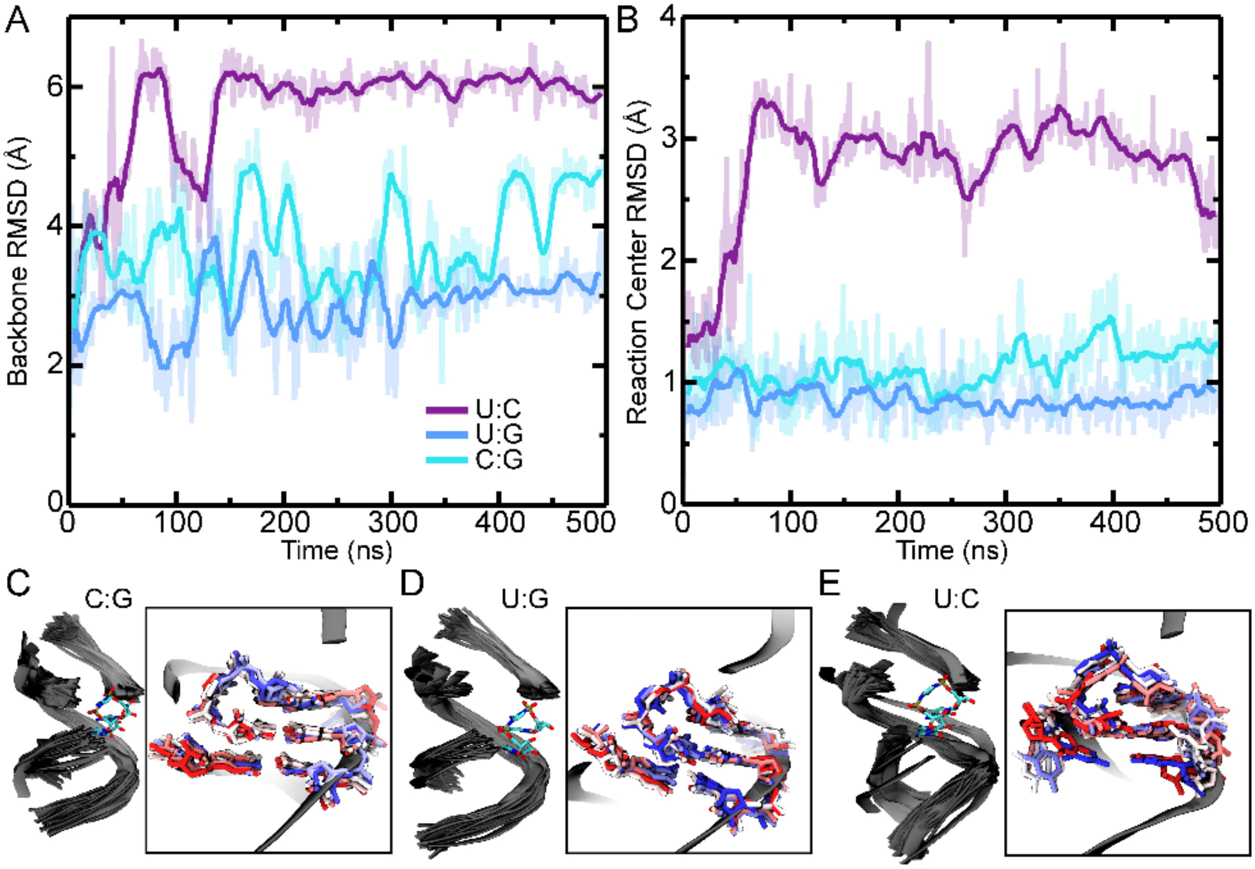


**Figure S14:** Unbinding of the U:C mismatched base pair relieves backbone strain in systems where the primer 3′-hydroxyl is deprotonated. **(A)** Backbone RMSD increases rapidly, then stabilizes with a U:C, while with C:G and U:G the initial increase is less pronounced, implying the canonical and U:G base pairs do not introduce the same geometric strain. **(B)** Reaction center RMSD increases and then stabilizes upon mismatch unbinding with U:C, while with C:G and U:G the reaction center is stable throughout the simulation. **(C-E)** Aligned structures of the duplex (left panels) and reaction center (right panels) shown at every 20 ns of the respective simulation. Reaction center figures are colored by timestep, where red is the first frame and blue is the final frame of the simulation.

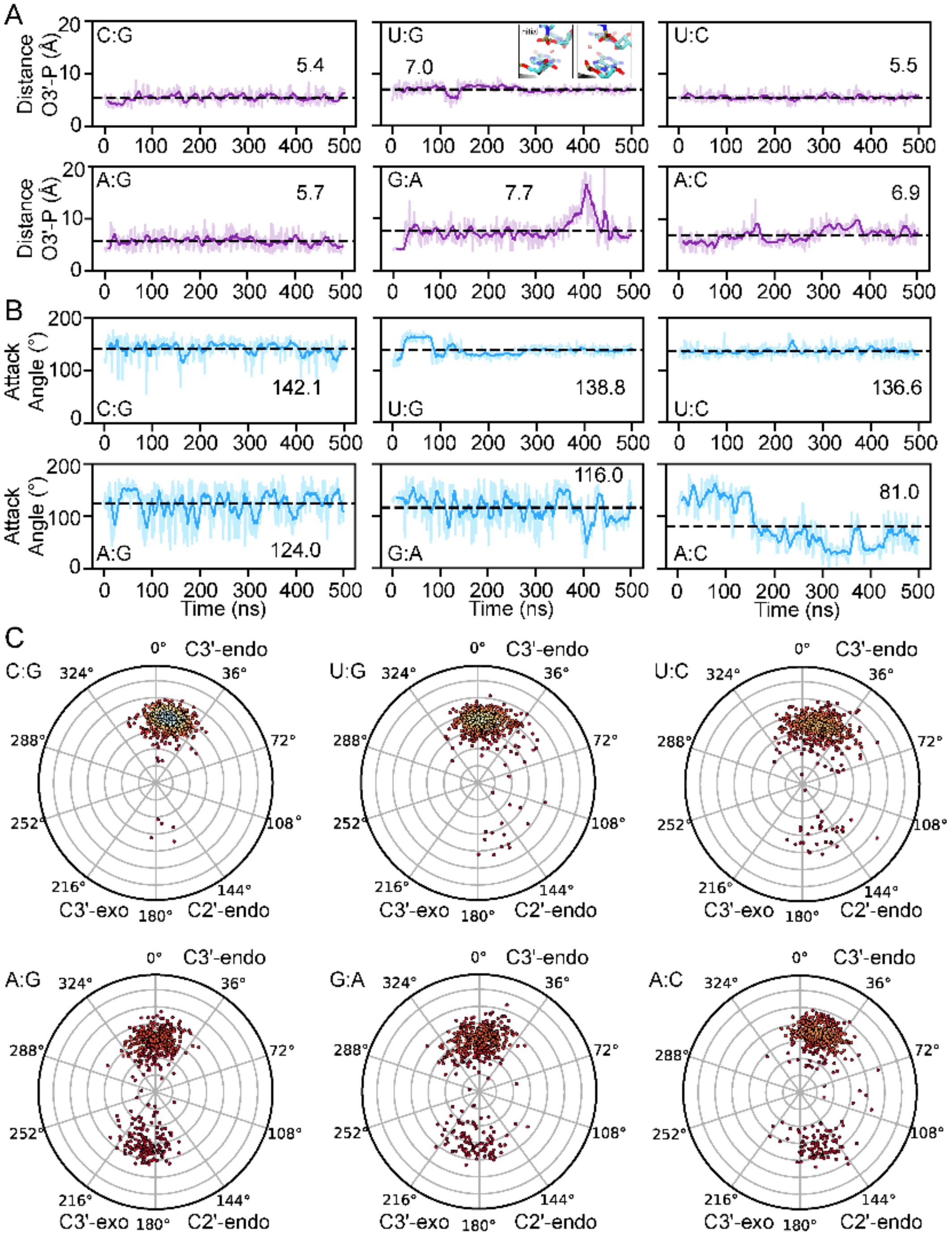


**Figure S15:** Geometric parameters of the protonated reaction center correlate with reaction rate. O3′-P distance **(A)**, attack angle **(B)**, and sugar puckering angle **(C)** for the labeled systems, as defined in Figure 6. Numbers in (A) and (B) correspond to the average value shown in the ticked black line. The inset in U:G in (A) shows the change in $Mg^{2+}$ coordination from the $S_p$ to the $R_p$ oxygen.

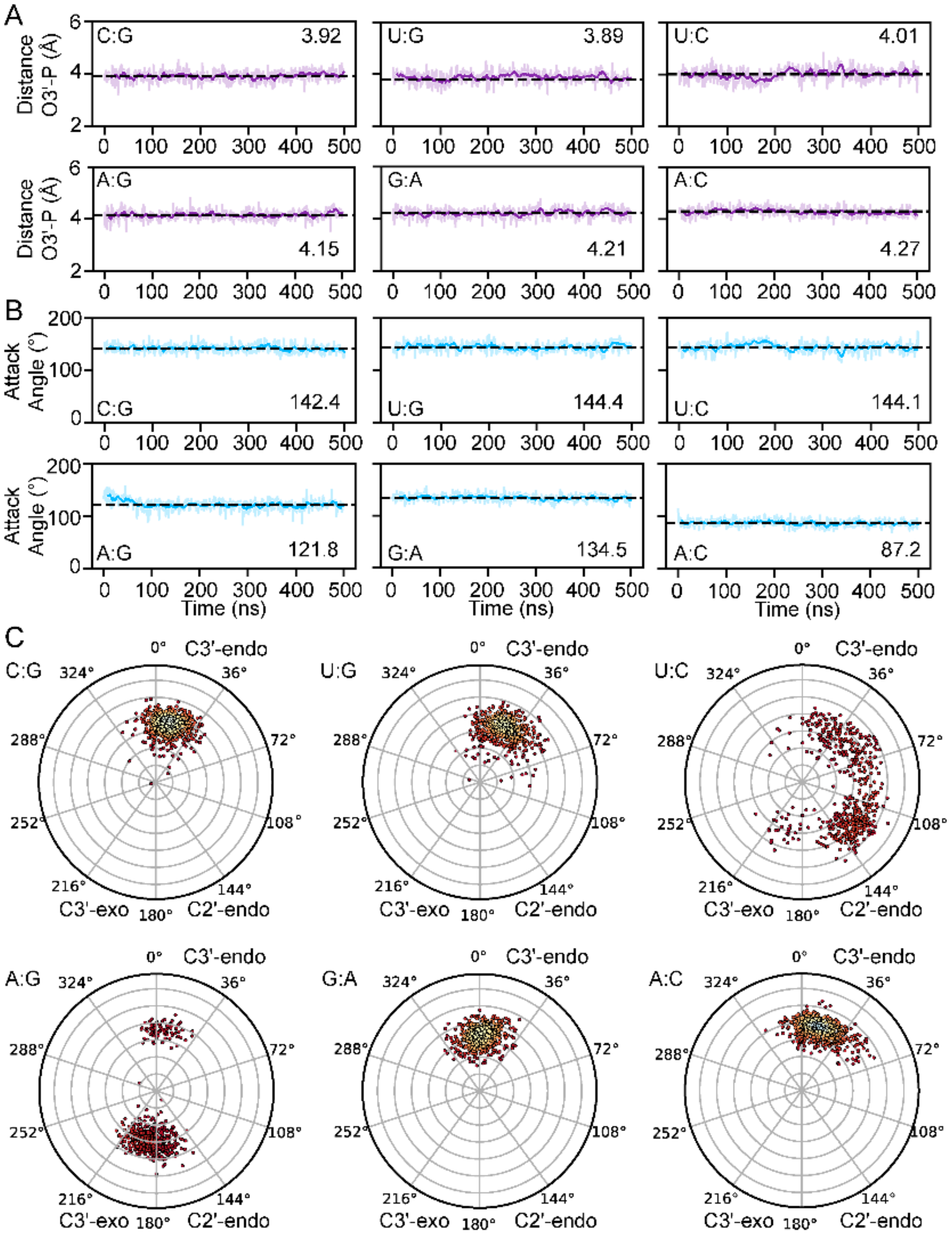


**Figure S16:** Geometric parameters of the deprotonated reaction center correlate with reaction rate. O3′-P distance **(A)**, attack angle **(B)**, and sugar puckering angle **(C)** for the labeled systems, as defined in Figure 6. Numbers in (A) and (B) correspond to the average value shown in the ticked black line.

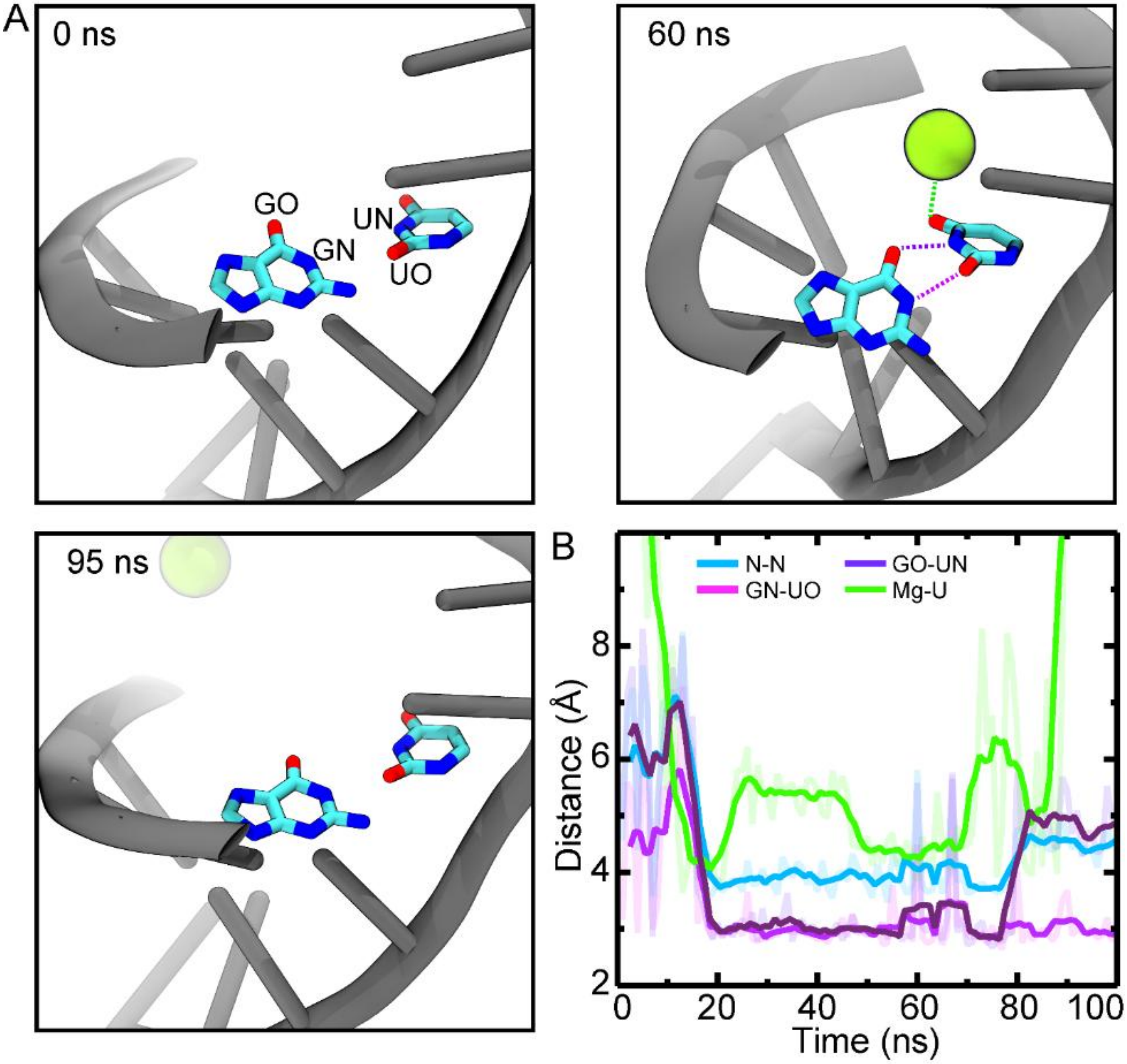


**Figure S17:** Binding of $Mg^{2+}$ in U:G stabilizes the mismatch pair in systems where the primer 3′-hydroxyl is protonated. **(A)** Snapshots of the U:G simulation at the given timepoints, showing the formation of an outer-sphere interaction of $Mg^{2+}$ to the template uracil that induces a closer interaction between the U:G nucleobases. **(B)** The distances of the atoms that are tracked in panel (A) across 100 nanoseconds. As the $Mg^{2+}$ binds (green line), the two interactions between U:G are stabilized (purple and pink lines). After the $Mg^{2+}$ leaves, only one of these two interactions remains.

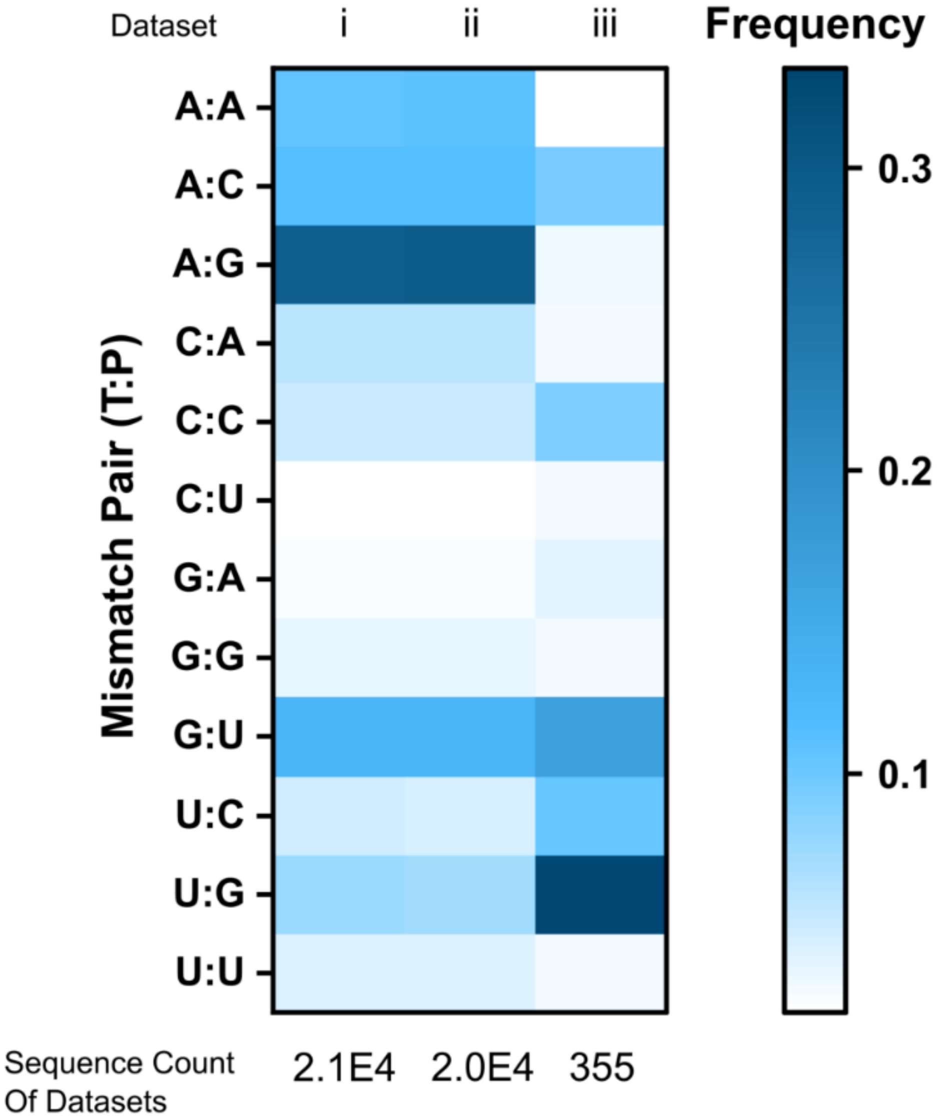


**Figure S18:** Error frequencies obtained from a previous sequencing experiment of non-enzymatic primer extension on a randomized hairpin template. From left to right, the three datasets represent the number of all of the observed mismatches at the primer + 1 position; the number of mismatches at the primer + 1 position that are terminal (terminal mismatches), and number of mismatches at the primer + 1 position that were correctly extended at the primer + 2 position (internal mismatches).

| *Sequence ID* | *Sequence (5′ → 3′)* | Description |
| --- | --- | --- |
| T1 | 5′-AUA UCU GAC AUC GG **C**CG UUA CUC ACU-3′ | Templates used in the stalled primer extension experiments with varying nucleotides in the position complementary to the last nucleotide of the primer. |
| T2 | 5′-AUA UCU GAC AUC GG **A**CG UUA CUC ACU-3′ | |
| T3 | 5′-AUA UCU GAC AUC GG **G**CG UUA CUC ACU-3′ | |
| T4 | 5′-AUA UCU GAC AUC GG **U**CG UUA CUC ACU-3′ | |
| P1 | 5′-AGU GAG UAA CG**G**-3′ | Primers with varying 3′ terminal nucleotides. |
| P2 | 5′-AGU GAG UAA CG**U**-3′ | |
| P3 | 5′-AGU GAG UAA CG**C**-3′ | |
| P4 | 5′-AGU GAG UAA CG**A**-3′ | |
| H1 | 5′-GAU GUC AGA UAU-3′ | Helper oligonucleotides complementary to the 5′ end of the template. H1+1 was used with activated monomers. |
| H1+1 | 5′-C GAU GUC AGA UAU-3′ | |
| T4UU | 5′-AUA UCU GAC AUC **UU** UCG UUA CUC ACU-3′ | T4 with different dimer binding sites. |
| T4AA | 5′-AUA UCU GAC AUC **AA** UCG UUA CUC ACU-3′ | |
| T4CC | 5′-AUA UCU GAC AUC **CC** UCG UUA CUC ACU-3′ | |
| T4-$s^2U$ | 5′-AUA UCU GAC AUC GG$\mathbf{s^2U}$CG UUA CUC ACU-3′ | Template used in Figure S6 |
| mT1 | 5′-**C**CU ACU CAG-3′ | Oligonucleotides with varying terminal nucleotides used in the melting experiments. |
| mT2 | 5′-**A**CU ACU CAG-3′ | |
| mT3 | 5′-**G**CU ACU CAG-3′ | |
| mT4 | 5′-**U**CU ACU CAG-3′ | |
| mP1 | 5′-CUG AGU AG**G**-3′ | |
| mP2 | 5′-CUG AGU AG**U**-3′ | |
| mP3 | 5′-CUG AGU AG**C**-3′ | |
| mP4 | 5′-CUG AGU AG**A**-3′ | |
| cT1 | 5′-AGT GAG TAA CGG CC GAT GTC AGA TAT | Complementary DNA of T1. Used in the quench buffers |

**Table S1:** List of RNA oligonucleotides used in the study.

| Compound | Abbreviation |
| --- | --- |
| 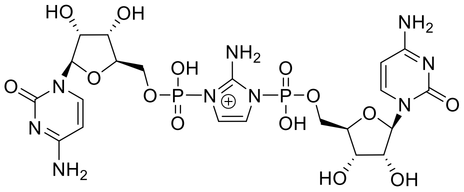<br><br>1,3-di-(cytidine-5′phosphoryl)-2-aminoimidazolium | C*C |
| 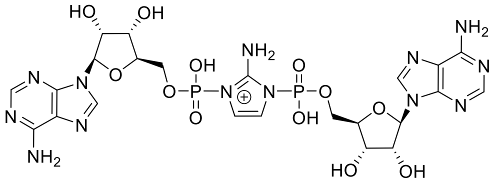<br><br>1,3-di-(adenosine-5′phosphoryl)-2-aminoimidazolium | A*A |
| 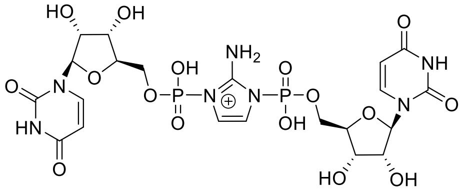<br><br>1,3-di-(uridine-5′phosphoryl)-2-aminoimidazolium | U*U |
| 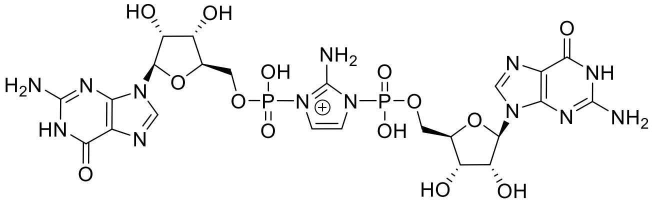<br><br>1,3-di-(guanosine-5′phosphoryl)-2-aminoimidazolium | G*G |
| 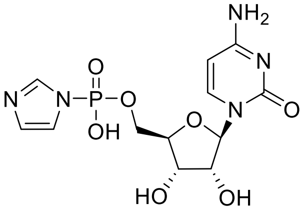<br><br>Cytidine 5′-phosphorimidazolide | *C |

**Table S2:** Structures, names, and abbreviations of the substrates used in the study.

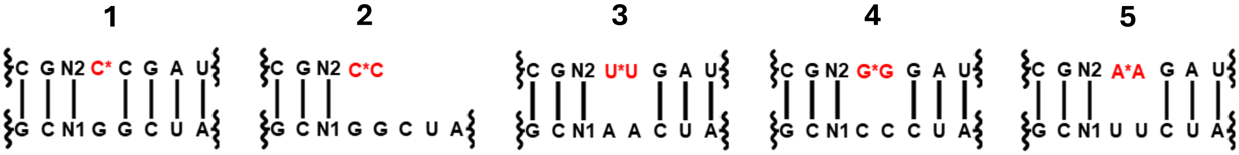


| **Base Pair N1:N2** | **U:A** | | **U:G** | |
|---|---|---|---|---|
| **Construct** | **$k_{obs, max}$ ($h^{-1}$)** | **$K_m$ (mM)** | **$k_{obs, max}$ ($h^{-1}$)** | **$K_m$ (mM)** |
| 1 | 0.028±0.002 | 10±4 | 0.063±0.005 | 12±4 |
| 2 | 9.3±0.8 | 56±10 | 44±3 | 90±9 |
| 3 | 2.8±0.2 | 51±8 | 3.6±0.5 | 100±21 |
| 4 | 18±0.7 | 0.011±0.002 | 110±3 | 0.095±0.009 |
| 5 | 6.6±0.2 | 0.86±0.1 | 25±2 | 3.9±0.8 |

**Table S3:** Michaelis-Menten parameters for primer extension reactions with different constructs and conditions. Top row: Diagrams of constructs 1-5 used for kinetic analysis. Primer extension following the U:G mismatch was tested using imidazole-activated monomers (construct 1), primer template complex without the helper oligonucleotide (construct 2), and three other dinucleotide substrates (U*U, G*G, and A*A) (constructs 3, 4 and 5). Columns 2 and 3 from the left show $k_{obs, max}$ and $K_m$ for primer extension following a U:A WC-pair; columns 4 and 5 show $k_{obs, max}$ and $K_m$ for primer extension following a U:G mismatch.

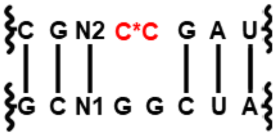


| **Base Pair N1:N2** | **U:A** | | **U:C** | |
|---|---|---|---|---|
| **[Mg2+] (mM)** | **$k_{obs, max}$ ($h^{-1}$)** | **Km (mM)** | **$k_{obs, max}$ ($h^{-1}$)** | **Km (mM)** |
| 5 | 2.63±0.02 | 0.57±0.02 | 0.42±0.01 | 4.8±0.5 |
| 25 | 10.8±0.2 | 0.45±0.05 | 2.8±0.1 | 13±1 |
| 100 | 26.0±0.4 | 0.60±0.04 | 6.9±0.2 | 12.0±0.7 |
| 200 | 42±1 | 0.50±0.07 | 11±0.3 | 10.6±0.7 |

**Table S4:** The impact of $Mg^{2+}$ concentration on post-mismatch stalling of a terminal U:C pair. Construct and reaction conditions as in Figure 1, except for varying $Mg^{2+}$ concentrations.

**1**

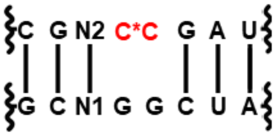


**2**

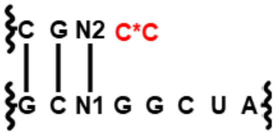


| **Base Pair N1:N2** | **U:A** | | **U:C** | |
|---|---|---|---|---|
| **Construct** | **$k_{obs, max}$ ($h^{-1}$)** | **Km (mM)** | **$k_{obs, max}$ ($h^{-1}$)** | **Km (mM)** |
| 1 | 26.0±0.4 | 0.60±0.04 | 6.9±0.2 | 12.0±0.7 |
| 2 | 9.3±0.8 | 56±10 | 0.64±0.03 | 46±5 |

**Table S5:** Kinetic parameters for the U:A and U:C pair with and without a downstream helper oligo. The reaction conditions and buffers used in the experiment are identical to those in the initial 16 Michaelis-Menten experiments (Figure 1).
